# Genome-scale cell surface crowding measurements identify regulators of plasma membrane accessibility

**DOI:** 10.64898/2026.12.08.772425

**Authors:** Daniel S.W. Lee, Esther J.Y. Kim, Ellen A. Robey, Daniel A. Fletcher

**Affiliations:** Department of Bioengineering, University of California, Berkeley, CA, USA 94720; Division of Immunology and Molecular Medicine, Department of Molecular and Cell Biology, University of California, Berkeley, CA, USA 94720; Department of Integrated Medicine and Biochemistry, Keio University School of Medicine, Tokyo, Japan; Chan-Zuckerberg Biohub, San Francisco, CA

## Abstract

Mammalian cells interact with their environment using thousands of surface molecules. These proteins, glycoproteins, and glycolipids, known as the glycocalyx, sterically shield membrane-anchored receptors. To identify regulators of membrane accessibility, we developed CROWD-seq, a method to measure the cell surface crowding barrier in a whole-genome CRISPRi screen. In addition to the expected role of tall glycoproteins, we find that knockdown of intracellular proteins has an equally important effect on membrane accessibility. Specifically, we identified two key regulatory pathways: actin-based membrane-cortex attachment, which locally and dynamically modulates effective membrane surface area, and biosynthetic flux, which globally alters surface protein populations over hours. Surprisingly, cell surface RNAs (csRNAs) play a major role in surface crowding, and we show that removing csRNAs from murine T cells increases their response to surface stimulation. These results identify mechanisms used by cells to regulate surface accessibility, offering strategies to tune cell-cell interactions.

## Introduction

The surface of the mammalian cell is densely populated with a diverse array of molecules, including proteins, glycoproteins, and glycolipids^1^. Collectively referred to as the glycocalyx, these molecules each occupy space on the plasma membrane that depends in part on their structure, size, and glycosylation. Estimates suggest there are approximately 3000 cell surface proteins in the human genome^2^, with the plasma membrane of metazoan cells displaying as many as 20,000 per square micron^3^. Given that cell surface proteins range in height from <1 nm to >500 nm when fully extended and fluctuate thermally, the crowded cell surface has been increasingly appreciated as a physical barrier to cell-cell interactions^4^.

This crowding barrier is thought to impact diverse cell behaviors. In the context of the immune system, blocking or shrouding of antigens and antibodies can disrupt immune recognition^1,5^, hindering both phagocytosis^6,7^ and T cell killing^8^. Similarly, tumor cells across many cancer types are found to have a bulky glycocalyx^9^, potentially an adaptation to increase immune avoidance. Conversely, modifying the glycan profile of CAR-T cells has been shown to alter ligand accessibility and prevent allogenic immunity, shielding CAR-Ts from rejection due to patients’ primary immune response^10^. Consistent with this, the therapeutic efficacy of cell-based immunotherapies has been shown to be correlated with effective target antigen density^11–13^. However, antigen density is generally quantified by flow cytometry, in which labeled antibodies must bind surface antigens that may be obscured by surface crowding, especially membrane proximal antigens. How surface crowding is controlled by cells is poorly understood but could be important for interpreting changes in cell-cell interactions and engineering improved immunotherapies^14,15^.

We previously developed a method to directly quantify cell surface crowding based on IgG antibody binding to a biotinylated surface-tethered DNA oligomer that acts like a membrane-proximal synthetic receptor^16^. Using this crowding sensor, we found that the energy penalty *ΔU_s_* associated with binding of an antibody to a crowded cell surface is typically 2-3 *k_B_T*, which corresponds to an approximately ∼10-fold higher dissociation constant (*K_d_*) than that of a bare bead with the same synthetic receptor^16^. We used this sensor to show that cell surface crowding acts as a barrier to cell-cell fusion and decreases during myoblast differentiation^17^, and others have used imaging to measure changes in thickness of the cell surface of cancer and immune cells^8,18,19^. However, it remains unclear whether the presence of large glycoproteins is solely responsible for cell surface crowding or whether other cellular processes could play a role in regulating surface accessibility.

In this work, we developed CROWD-seq, a multiplexed, sequencing-based version of our crowding sensor assay and combined it with an unbiased, pooled CRISPR inhibition (CRISPRi) screening assay. Pooled CRISPRi screening is now broadly used to interrogate cell biological phenotypes in the context of phagocytosis^20^, cell migration^21^, and cell morphology^22^, though screening of biophysical properties has been more limited^23,24^. Here, we used a pooled CRISPRi library to generate genome-scale perturbations in cell surface crowding and applied our crowding sensor to estimate the change in cell surface crowding due to each gene knockdown. Our findings from analysis of the screen and additional live cell experiments identify key genes and associated cellular processes that regulate cell surface crowding. In addition to the expected role of tall glycoproteins, we found and validated two key intracellular processes that tune cell surface crowding locally and globally: membrane-cortex attachment and protein biosynthesis. The strongest effect came from knockdown of a subset of ribosomal proteins that increased the presence of RNA on the surface, which increases cell surface crowding. We show that removing cell surface RNA results in an increase in T cell signaling frequency and amplitude in primary murine cells. These results highlight multiple mechanisms that cells can use to alter their cell surface crowding, creating opportunities for engineering cell surface crowding to improve immunotherapies and manage dysregulated cell-cell interactions.

## Results

### Regulators of cell surface crowding can be identified in a whole genome CRISPRi screen

We utilized a Jurkat E6.1 cell line, a common culture model for human T lymphocytes, for the CRISPRi screen. This Jurkat line stably expressed a dead Cas9 (dCas9) fused to a blue fluorescent protein (BFP) reporter and a Krüppel associated box (KRAB) domain, which has been previously used to achieve robust and specific transcriptional repression of a gene targeted by a guide RNA (gRNA)^25^. This line was infected with pooled lentivirus generated from the CRISPRiv2 sgRNA library designed to have fivefold coverage of 18,905 protein-coding genes comprising the entire human genome^26^, which we hypothesized would produce an ensemble of cells with a range of cell surface crowding changes (Fig. 1A).

**Figure 1:**
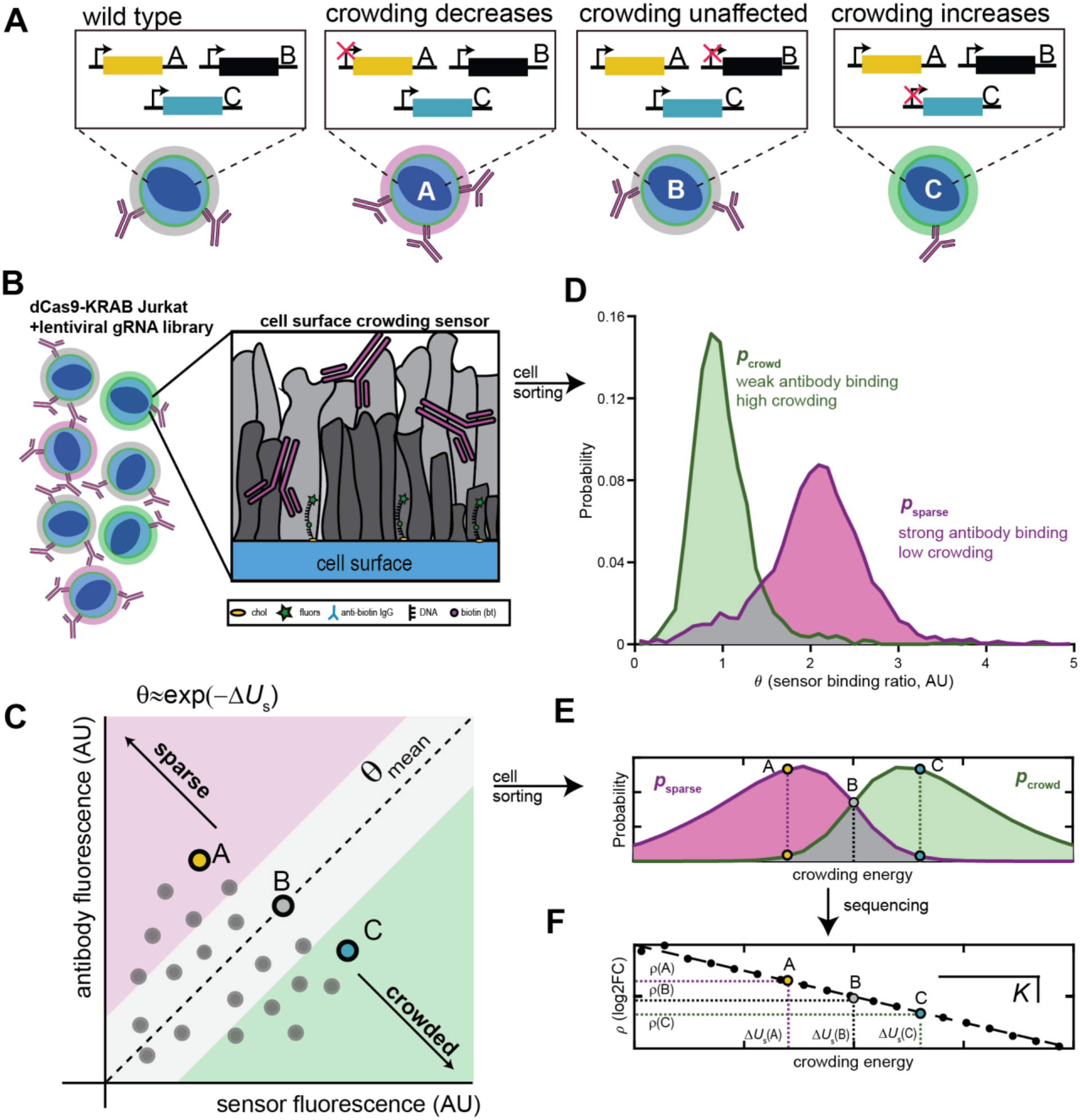
Designing a pipeline for multiplexed surface crowding measurements. **A,** Cell surface crowding can be perturbed by transcriptional knockdown of particular genes. **B,** To set up the CRISPR screen, Jurkat cells expressing a KRAB domain were transduced with a whole-genome sgRNA library and puromycin selected. They were then stained with our oligo-based crowding sensor and antibody and fixed. The fluorescence ratio of antibody to oligo reports on the sensor *K_d_* and thus crowding energy. **C,** Cells were sorted by sensor binding ratio, as read out by a ratiometric oligo sensor. Yellow, grey, and cyan dots reflect behavior of example cells in A. **D,** Following sorting, sensor occupancy was measured again to confirm separation into two differentially crowded populations, *p_sparse_* and *p_crowd_* as shown by the plotted histograms. They were then sequenced and relative abundances were calculated for each gene across 3 biologically independent replicates. **E,** We generated a simple model for crowding-based sorting; in it, cells are split into two populations, one of higher (*p_crowd_*) and one of lower crowding (*p_sparse_*), according to a switch-like function (Supplementary Information). **F,** Crowding energy can be directly mapped onto log2FC in our simple model, including for example cells (yellow, grey, and cyan points), demonstrating agreement between numerical simulation (solid points) and analytical prediction (dashed line).

Following puromycin selection, the cells expressing a genome-wide guide pool were labeled with the crowding sensor, consisting of the fluorescently labeled membrane-anchored biotinylated DNA oligo and fluorescently labeled anti-biotin antibody (Fig. 1B). The cells were then fixed and sorted into two bins based on the crowding sensor fluorescence ratio, where high antibody:oligo ratio reported lower surface crowding, while low antibody:oligo ratio reported higher surface crowding (Fig. 1C, 1D). Finally, we deep-sequenced both sorted populations of cells and confirmed sufficient library coverage for each replicate, with both sorted populations containing at least 3 sgRNAs for at least 95% of genes (Fig. S1). To evaluate enrichment, we calculated relative abundances for each gene giving a log2FC value corresponding to the quantitative surface crowding level of each knockdown.

### CROWD-seq directly maps sequencing readouts to surface crowding energy measurements

We next used the sorted populations to quantify the energetic impact of each knockdown, which we could then use to define a criterion for identifying hits. Because the distribution of fluorescence ratios in each sorted bin contained long, overlapping tails (Fig. 1D), we hypothesized that the relative enrichment of each knockdown in the bins could be mapped directly onto the change in crowding energy barrier due to that gene. We tested this concept by deriving an analytical Bayesian model (Fig. 1E, F) that takes the sequencing and fluorescence readouts as marginals of a shared joint distribution (see Supplementary information), reminiscent of previously developed Sort-seq frameworks^27^. Since the surface crowding energy barrier is linked to the dissociation constant of a binder, we named our approach CROWD-seq (**C**alibrated **R**eadout **O**f **W**hole-cell **D**issociation constants by **seq**uencing).

Comparing the measured sensor occupancy for the high- and low-crowding bins as in our model, we calculated the relative abundance *ρ* as a function of the change in *ΔU_s_*, which itself is the surface energy of the wild-type referenced to a bare bead (Fig. 2A). We found that while it saturated at the extremes, indicating that the probability of sorting into either a high or low crowding bin reached a maximum, the intermediate behavior could be approximated as linear, as in our simple model (Fig. 1F), with a sigmoidal *tanh* fit empirically capturing these behaviors. Next, to estimate the energy scale of our knockdowns, we analyzed the distribution of effect sizes (*ρ*) after filtering for genes which have been shown to be expressed at a level of greater than 3 transcripts per million in Jurkat cells^28^ and found that they were tightly distributed, with *σ_ρ_* = 1.38, corresponding to approximately 0.08 *k*_B_*T* (Fig. 2B), well beneath the energy scale of thermal fluctuations.

**Figure 2:**
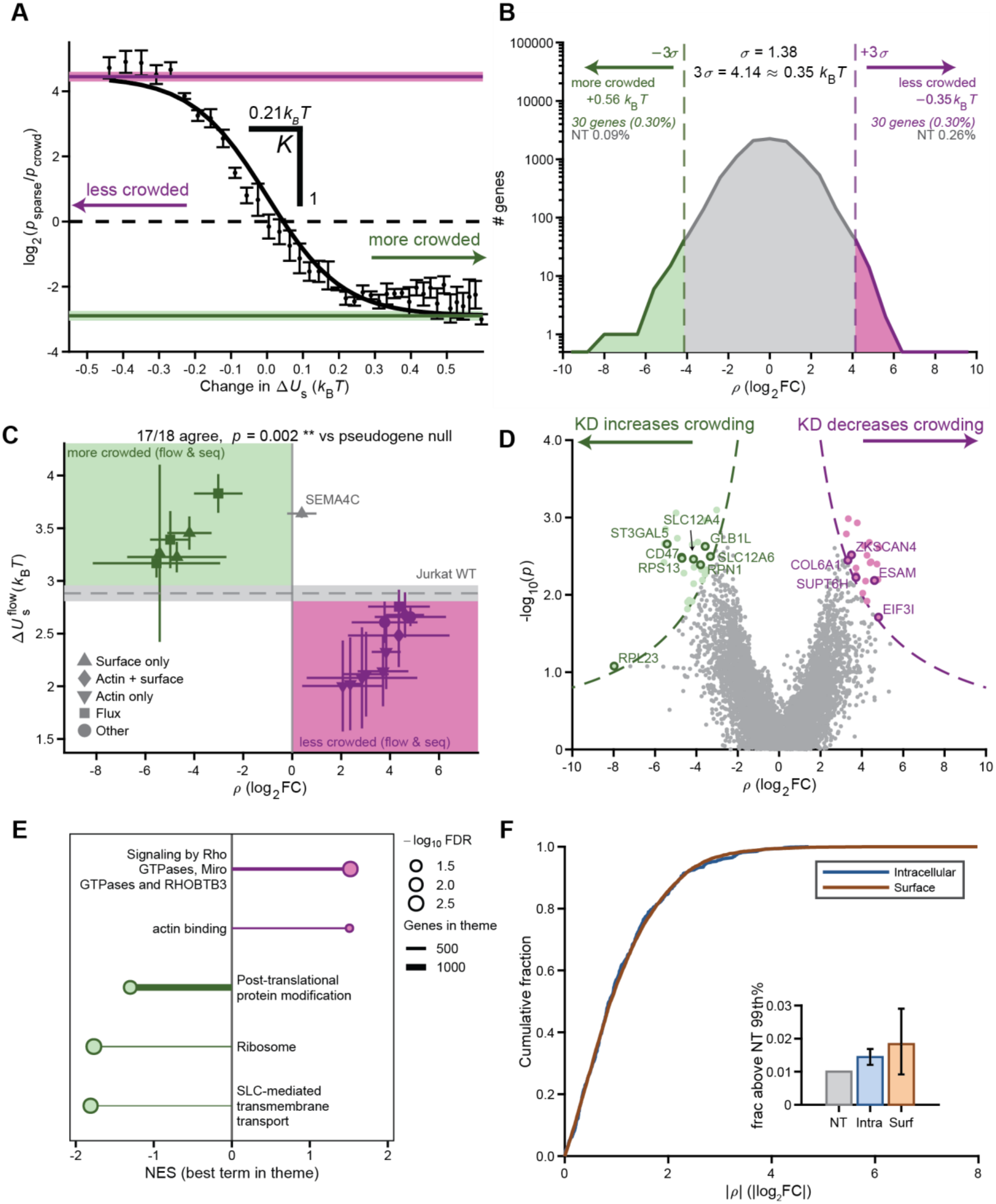
Analyzing and validating a whole genome crowding screen. **A,** The sorted populations were used to map *ρ* (log2FC) onto crowding energy by taking the ratio of the two distributions as a function of *ΔU_s_* (error bar reflects SEM over 3 biologically independent replicates). The ratio of the probabilities was fit to a hyperbolic tangent function (solid black line), *L tan*ℎ (*KΔU_s_*) + *c*, where *c* ± *L* gives the range of the sigmoidal mapping (green and magenta lines, respectively) and 1/*K* defines the range over which the readout is linear. Based on the model fit parameters, the relative enrichment saturated at *ρ* = −2.8 and *ρ* = 4.4, and the linear regime (i.e., Δ*U_s_* < 1/*K*) for −0.21*k_B_T* < *ΔU_s_* < 0.21*k_B_T*. **B,** The distribution of effect sizes in the screen is narrow, with *σ* = 1.38 and marginally above nontarget control, with only about 60 genes that fall outside 3*σ* away from the mean, indicated by dashed vertical lines. **C,** Generating individual knockdown verified that of 18 tested knockdowns, only one (SEMA4C) did not alter crowding in the direction predicted by sequencing data; at the measured false-discovery rate, pseudogenes from the nontarget null would replicate this result with *p* = 0.002. Purple coloration indicates a decrease in crowding read out by both sequencing and single K/D; green indicates an increase in crowding read out by both methods. Error bars reflect SEM over 3 biologically independent replicates. **D,** Volcano plot demonstrating hits whose knockdown increase or decrease crowding, respectively. A threshold value of |*ρ* log_10_(*p*) | > 8 was applied (green and purple dashed lines, respectively), and selected hits were plotted in green or purple, and non-hit genes were plotted in grey. **E,** Preranked gene set enrichment analysis of the ranked effect size distribution within expressed genes was performed for gene sets between 100 and 2000 genes and then clustered into themes. For each theme, the GO term with the lowest adjusted *p* value (by Benjamini-Hochberg correction) is shown as a representative. Stem length corresponds to normalized enrichment score for each GO term; thickness indicates GO term size, and point size corresponds to FDR. **F,** Cumulative distribution functions were plotted for intracellular (blue) and cell surface (orange) knockdowns and found to be nearly identical ( *ρ* = −0.00371) and not significantly different by Mann-Whitney U test *p* = 0.89 (ns). The fraction of knockdowns with a larger effect size than the 99^th^ percentile of nontarget control was calculated for each population as a metric of outlier distribution density (inset). Error bars reflect 95% confidence interval calculated by bootstrap resampling and overlapped between for the surface (0.9, 2.9) but not for intracellular genes (1.2, 1.7).

### Individual knockdowns produce modest but robust changes in surface crowding

At a threshold ≥ 3*σ* ≈ 0.35*k*_B_*T*, which is just beyond the linear regime of the calibration ( 1/*K* = 0.21*k*_B_*T*, Fig. 2A), the percentage of expressed genes that affected surface crowding was only slightly (1.7-fold) enriched compared to nontarget pseudogenes. We speculated that because crowding collectively emerges from the presence of many different macromolecules on the cell surface, individual effect sizes might be small. Thus, to validate our approach, we arbitrarily selected 18 genes of interest (Table S1) spanning a range of effect sizes based upon their Mann-Whitney *p* value (tested against the null pseudogene distribution).

The selected 18 genes coded for proteins of assorted localization, function, and expression level; they included several canonical actin-binding proteins such as CORO1A and ARPC3, RNA editing enzyme ADAT3, zinc finger containing protein ZBTB8OS, several cell surface proteins including KCNG3, whose knockdown surprisingly increased crowding, and C8orf37, a ciliary protein which is expressed but has no known function in lymphoid cells. We generated single knockdown lines from the top predicted sgRNA for each gene (Table S2) and, after selection and knockdown validation (Fig. S1), we measured cell surface crowding in bulk, calculating full crowding isotherms using antibody titration and comparing the measured dissociation constants to wild-type control (Fig. S2).

Of the 18 genes tested, 17 of the 18 had the same directional effect on crowding as the screen, which was significantly greater than would be expected from nontarget controls (*p* = 0.0018; Fig. 2C, Fig. S3). Together, these results suggested that even the relatively modest effects read out from the screen were reliable. We therefore chose a hit threshold equivalent to a *p* value of 0.01 at an effect size of about 3*σ* = 0.35*k*_B_*T*, i.e., |*ρ* log_10_ *p*| > 8.

### Pathway-level enrichment signals point to intracellular regulation of the cell surface

We identified 43 genes whose knockdown significantly drove surface crowding either up or down according to our hit threshold of |*ρ* log_10_ *p*| > 8 and were confirmed to be expressed in Jurkats (Fig. 2D). While the energetic contributions of individual hits were typically modest, examining them individually (Table S3) hinted at a range of larger, pathway-level trends that could lead to insight into how cell surface crowding is regulated. While one might expect the knockdown of bulky and/or highly expressed cell surface proteins to decrease crowding, we observed that knockdown of *CD47*, one of the most highly expressed ectodomains in T cells, strongly and significantly increased crowding. While CD47 is known as a “don’t-eat-me” signal, it can also engage with many other cellular subsystems to organize the cell surface, including binding integrins^29^, engaging with lipid rafts^30,31^, and recruiting the actin cytoskeleton^32^. Knocking down CD47 could in turn disrupt other processes that together have the effect of decreasing membrane accessibility. Interestingly, many of the other top hits were not surface proteins: knockdown of genes related to transcription (*ZKSCAN4*, *PSIP1, SUPT6H)* or translation (*EIF3I, LAGE3)* decreased crowding. At the same time, however, translation-related knockdowns of *RPS13*, *RPL23*, and *EIF5* knockdowns increased crowding. Between these unusual results and their modest effect sizes as individual knockdowns, we hypothesized that systems of interacting genes from particular pathways might regulate crowding.

To identify these pathways, we performed pre-ranked gene set enrichment analysis (GSEA)^33–35^ over the genes that either increased or decreased crowding, filtering both gene background and queried lists for genes expressed in Jurkats. Terms with a Benjamini-Hochberg adjusted FDR<0.1 were hierarchically grouped^36^ by shared gene (Fig. S4) into five themes based on their overlap (Fig. 2E). Curiously, none of these results were specific to the cell surface: actin-binding, Rho GTPase, and ribosome are all intracellular, while post-translational protein modification and SLC-mediated transmembrane transport involve large numbers of intracellular genes.

Since we initially expected surface protein knockdown to influence crowding, we investigated genes coding for surface-localized proteins^2^ and compared their enrichment readouts to those of the rest of the genome. We examined their cumulative distribution functions (CDFs) and found they were essentially overlapping with intracellular genes (Δ*ρ* < 0.01, *p* = 0.89 by Mann-Whitney U test, Fig. 2F), contrary to our expectation. Moreover, our screen hits and single-gene validation experiments suggested that knockdown of surface proteins can both increase *and* decrease crowding.

### Surface proteins exhibit weakly size-dependent effects on crowding

To understand what properties of cell surface proteins dictated how they affect crowding, we first generated a volcano plot restricted to genes computationally predicted to code for surface proteins^2^ (Fig. 3A). Because the surfaceome is considerably smaller than the whole genome but has similar average effect size based on our above analysis, we lowered our expression level (TPM>0) and hit threshold |*ρ* log_10_ (*p*)| >6 to examine readouts for surface proteins on a gene-by-gene level. Under these conditions, more surface protein knockdowns increased crowding than decreased it. Furthermore, in our single-guide knockdown experiments (Fig. 3B), we directly recapitulated both increased and decreased crowding with direct flow measurement, largely in agreement with sequencing, particularly in the surprising case of CD47. Consistent with our earlier speculation about lateral organization and lipid rafts, knocking down *ST3GAL5*, a GM3 synthase, may increase crowding, potentially due to the role of glycosphingolipids in lipid microdomain organization.

**Figure 3:**
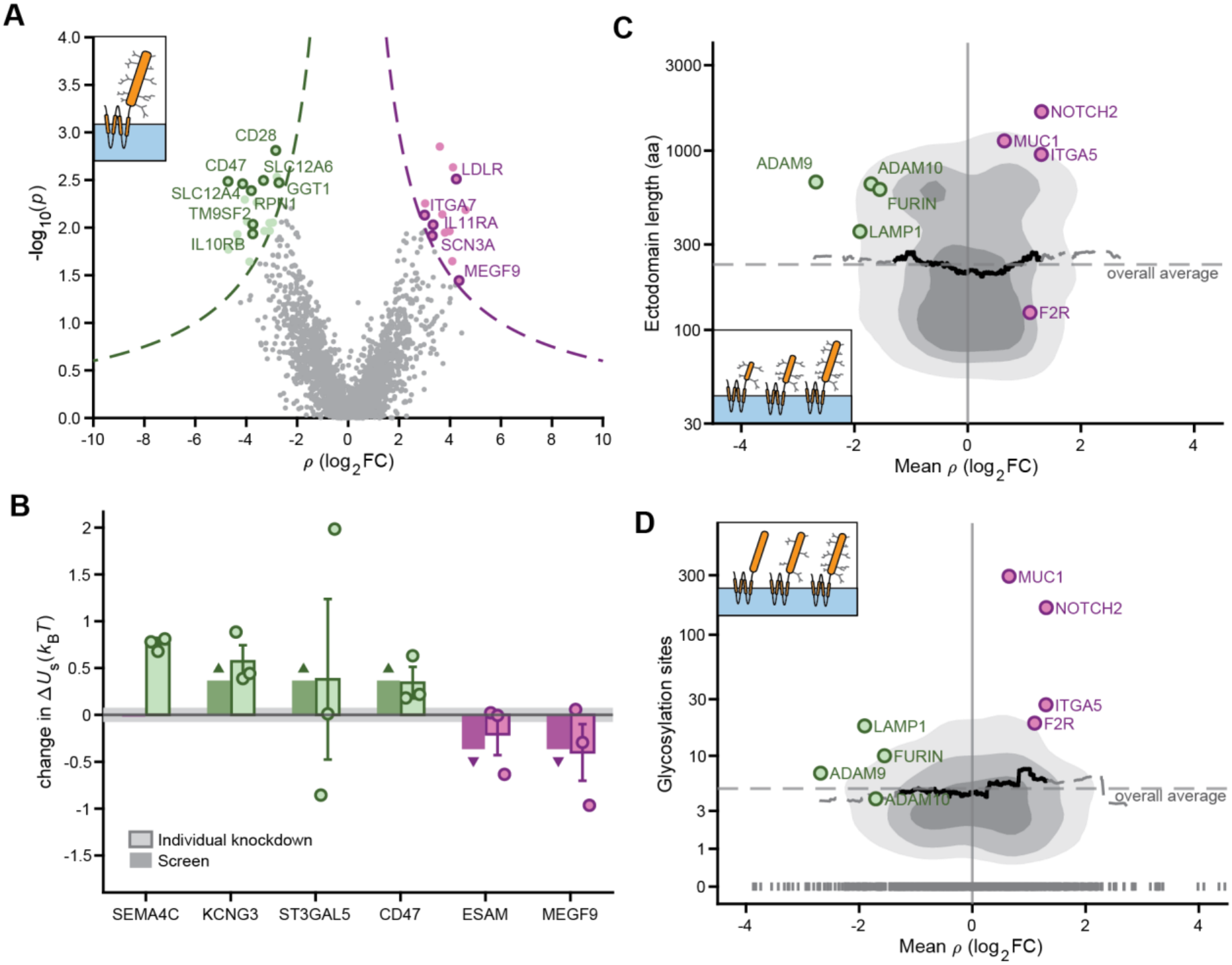
Surface protein composition affects membrane crowding. **A,** Volcano plot showing only genes expressed on the cell surface. A threshold value of |*ρ* log_10_ *p* | > 6 and TPM>0 was applied (green and purple dashed lines, respectively), and hits were plotted in green or purple (and labeled if they are known to be expressed in Jurkat cells), and non-hit genes were plotted in grey. **B,** Knockdown of selected surface proteins can increase or decrease crowding, respectively. **C,** A 2D kernel density estimate (KDE) was calculated for ectodomain size and crowding effect size (grey background). Black line depicts rolling median ectodomain length across a window of 300 nearest genes by *ρ* and becomes a grey dashed line at *ρ* = ±1.5 to reflect small-number and outlier noise, compared to overall median value (dashed horizontal line). Selected genes were highlighted and overlaid. **D**, 2D KDE with rolling average was calculated as in C, but for combined N- and O-glycosylation site number per protein and compared to crowding effect size, with the same highlighted genes as in C, but using a rolling mean with a window of 350 genes. Genes with 0 glycosylation sites were shown as a rug along the bottom of the plot.

We next evaluated the role of specific surface protein features on crowding, focusing on ectodomain size and glycosylation. We found that surface protein sequence length had a modest but nonmonotonic effect on crowding. Proteins that had a larger effect in either direction (increasing or decreasing crowding) tended to be larger based upon the slight U-shaped moving average trend and the bimodal kernel density estimate (KDE, which reflects the local probability density in two dimensions, Fig. 3C). We observed that the genes whose knockdown decreased crowding coded for proteins with larger ectodomains, but ones that increased crowding typically had functional roles in maintaining, organizing, or shedding the surface. To clarify the determinants of the decrease in crowding, we also examined the number of glycosylation sites in each of these genes, finding that the KDE was enriched for knockdowns which decrease crowding (i.e., positive *ρ*) for a higher number of glycosylation sites (Fig. 3D). The plotted genes, which all have relatively strong effects on crowding, including genes such as *F2R*, *ITGA5*, and *MUC1*, are uniformly well-glycosylated but not necessarily larger in ectodomain length. Overall, these results indicate that glycosylation and size are associated with surface proteins whose knockdowns decrease crowding.

### Actin-based protrusions and membrane-cortex attachment locally modulate surface crowding

Our GSEA analysis identified two actin cytoskeleton-related themes: actin binding proteins and Rho GTPases, which play roles in nucleating actin polymerization. In contrast to surface protein knockdowns increasing and decreasing crowding, knockdown of actin-related proteins consistently decreased surface crowding (Fig. 4A). The genes associated with the identified terms include major actin regulators such as parts of the ARP2/3 complex, *VASP*, and *CDC42.* Notably, all of the individual knockdown lines we generated and measured crowding in as part of our validation set (Fig. 4B), which included genes for prominent actin binding proteins such as GSN, CORO1A, ARPC3, and others, had even stronger effects than predicted by sequencing, which indicated that knockdown decrease crowding.

**Figure 4.**
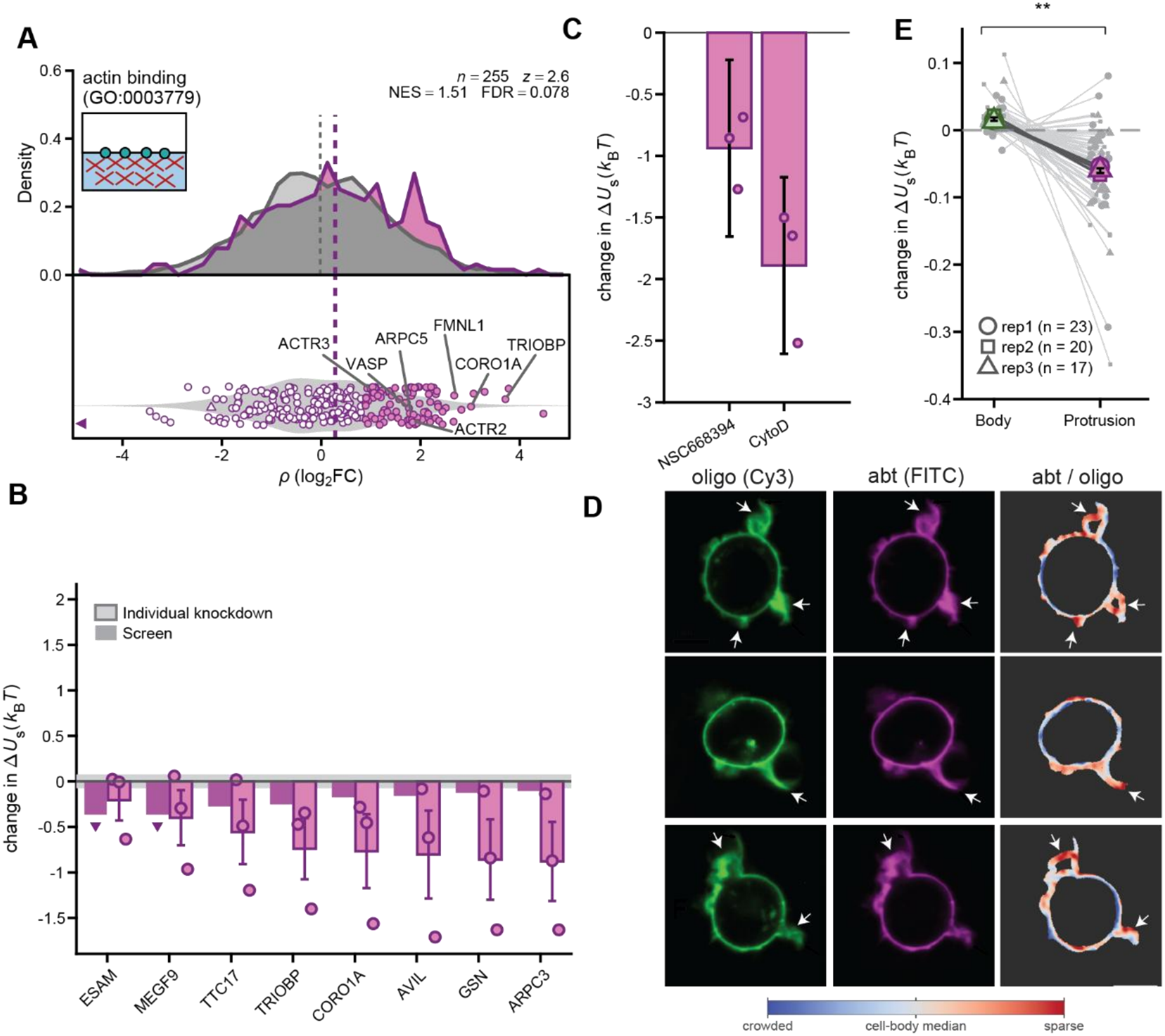
Local actin polymerization increases membrane accessibility. **A,** Preranked GSEA analysis revealed actin-binding proteins associated with decreased crowding after knockdown. Top: effect size distribution for actin binding genes (GO:0003779, purple) and total expressed gene background (gray). Bottom: Individual gene effect sizes overlaid on a violin plot reflecting overall expressed-gene effect size distribution. Leading edge genes were plotted in filled circles and selected members were labeled. **B,** Individual knockdowns of actin-related genes demonstrate that knockdown of genes important for cortical actin organization decreases crowding and typically show a directionally concurrent but quantitatively greater effect than predicted by sequencing. **C,** Jurkat cell crowding was measured after treatment with ezrin inhibitor NSC668394 for 30 minutes at 10 *μM* or cytochalasin D at 2 *μM* (error bars reflect SEM over three biologically independent replicates). **D,** Representative images of Jurkat cells incubated with Cy3 crowding probe, which readily incorporated into the cell surface, localizing to the membrane. The anti-biotin antibody readily bound to the crowding sensor. Calculating the sensor binding ratio in a pixelwise fashion highlights protrusions as having a higher binding ratio and thus more accessibility or less crowding (white arrows). **E.** Jurkat cells (*n*=60 cells over N=3 biological replicates) were imaged; the binding ratio of the oligo sensor was calculated for the cell surface and compared per-cell to that of protrusions. The crowding energy was lower for protrusions compared to rest of the cell surface, suggesting that protrusions are locally more accessible (*p=*0.006** by one-sample *t*-test over replicates).

To test this finding further, we first used a pharmacological approach to directly test how disrupting actin-membrane organization alters crowding. We treated wild-type Jurkat cells with the ezrin inhibitor NSC668394^37^, which disrupts actin-membrane tethers, or the actin polymerization inhibitor cytochalasin D (CytoD), for 30 minutes, followed by measuring cell surface crowding with our sensor. Consistent with our screen results, we find that both NSC668394 and CytoD cause decreases in cell surface crowding, which we hypothesize is because effective membrane area increases for the same set of cell surface proteins^38^, reducing their density. CytoD treatment, in particular, drove a decrease in crowding with a similar effect size to the largest perturbations measured in our screen (Fig. 4C).

If increases in effective membrane area are correlated with decreased crowding, we wondered whether local actin dynamics might directly alter crowding and membrane accessibility. We used confocal fluorescence microscopy to image Jurkat cells labeled with the crowding sensor and calculated crowding on a pixel-by-pixel basis (Fig. 4D). Strikingly, we observed that the actin-rich protrusions extended from the cell body appeared to have higher antibody:oligo ratio than the cell body, indicating that the protrusions are less crowded and more accessible than the rest of the cell surface. We analyzed *n*=60 cells, segmenting protrusions and using the local antibody:oligo ratio as a readout of crowding on the protrusion (Fig. S5). We found that the protrusion surfaces were ∼0.1k_B_T less crowded and more accessible than that of the cell body (Fig. 4E). We furthermore measured crowding in filamin-deficient, constitutively blebbing M2 melanoma cells^39,40^ and observed that newly formed blebs were substantially less crowded than the rest of the cell surface, supporting the idea that local increases in membrane area can dynamically lower surface crowding (Fig. S5).

### Disruption of surface protein delivery and removal can decrease or increase surface crowding

The largest theme in our GSEA analysis was ribosome-related, so we next asked whether protein production and degradation could alter crowding. Intuitively, we might expect that interfering with gene expression would result in a decrease rather than an increase in crowding. Our GO analysis indicated, however, that knocking down ribosomal proteins on average increased crowding (Fig. 5A). More specifically, our screen hits (Fig. 2D) indicate that knockdowns of translation-related proteins (*EIF3I, LAGE3*), or transcriptional machinery (*PSIP, SUPT6H*) decrease crowding, while knockdowns of genes like *ADAM9, ADAM10,* or *LAMP1* (Fig. 3D), all of which are involved in protein degradation, increased crowding. Similarly, in our validation experiments, we observed that *EIF5, UBL5* and *ZBTB8OS* knockdowns increased crowding, while *ADAT3* knockdown decreased it (Fig. 5B). Overall, this is consistent with the idea that protein flux is a key determinant of surface crowding, given the role of transcription and translation in replenishing cell surface proteins after turnover, while knockdowns that disrupt turnover—sheddases, peptidases, and endocytosis—increase crowding by hindering protein turnover and degradation.

**Figure 5:**
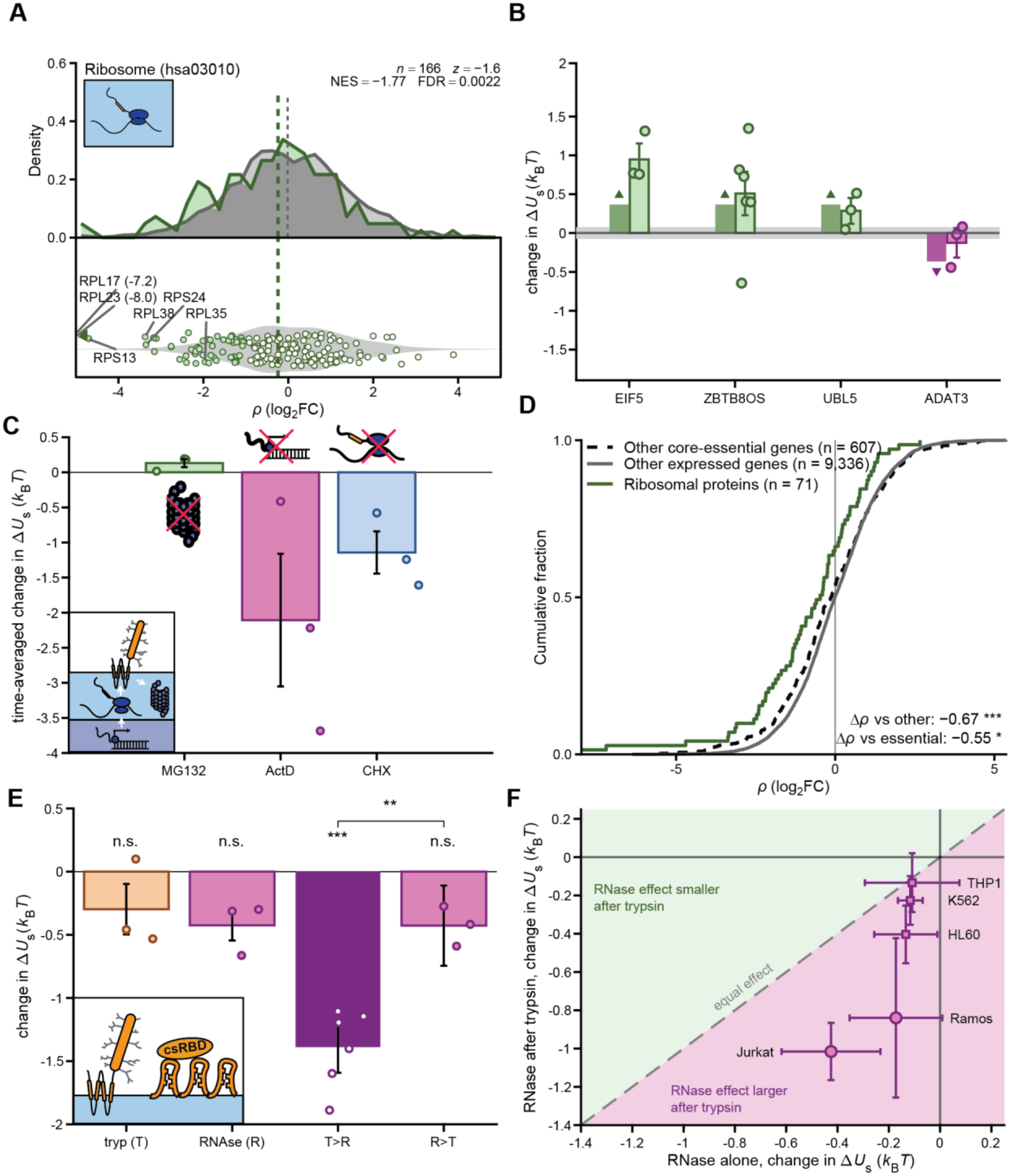
Transcription drives cell surface crowding by csRNA expression. **A,** Ribosomal genes were identified as a major theme for knockdowns that increased crowding by preranked GSEA. Top: effect size distribution for ribosome-related genes (hsa03010, green) and total expressed gene background (gray). Bottom: Individual gene effect sizes overlaid on a violin plot reflecting overall expressed-gene effect size distribution. Leading edge genes were plotted in filled circles and selected members were labeled. **B,** Crowding was measured for individually tested knockdowns and plotted next to sequenced-based, energy-calibrated readout to selected genes overlapping with both crowding changes and the GO terms plotted in A. **C,** To inhibit each of these respective processes, we treated cells with 1*μ*M actinomycin D or 100*μ*M cycloheximide for 0-24 hours and plotted the time-averaged effect. Error bars reflect SEM over 3 biologically and technically independent replicates. **D,** The cumulative distribution function of effect size was calculated for RPS/RPL genes, i.e., those coding for ribosomal proteins (green line), non-ribosomal core essential genes (dashed black line), and all other genes (grey line). The Hodges-Lehmann estimator was computed to estimate the shift in the distribution and assessed by Mann-Whitney U test followed by Bonferroni correction. We observed a significant increase in crowding for the ribosomal proteins compared to non-ribosomal core-essential genes^44^, Δ*ρ* = −0.55 * (adjusted *p* = 0.02) and all other expressed genes Δ*ρ* = −0.66*** (adjusted *p* = 0.00058). **E,** Crowding was measured and significance assessed by paired two-tailed Student’s *t* test with Bonferroni correction after cells were treated with trypsin for 10 minutes (*ns*, raw *p* = 0.28), RNase A for 15 minutes (*ns*, adjusted *p* = 0.42), trypsin followed by RNase A, (adjusted *p* = 5 × 10^−4^***) or RNase A followed by trypsin (*ns*, adjusted *p* = 0.21). Trypsin followed by RNase A had a significantly greater change in crowding than RNase A followed by trypsin (adjusted *p*=0.008** by Student’s two-tailed *t* test). **F,** We compared the change in surface crowding energy due to RNase treatment to that due to RNase treatment following gentle trypsinization in 4 additional cell lines of different origins (circle points for lymphoid, and square for myeloid). Error bars reflect SEM over 3 biologically independent replicates. Dashed line reflects slope 1, wherein trypsinization would have no effect on the change in crowding due to RNase treatment.

To disentangle how the balance of protein expression and degradation impacts surface crowding, we used pharmacological perturbations to orthogonally assay the effect of transcription, translation, and protease inhibition. We used actinomycin D, an inhibitor of RNA polymerase^41^, to inhibit transcription; cycloheximide, which blocks translational elongation by binding the 60S ribosomal subunit^42^ to inhibit translation; and MG132, an inhibitor of the 26S proteasome, to inhibit proteasomal degradation^43^. We treated cells for 24 hours with each drug and quantified surface crowding as a function of time. ActD and cycloheximide resulted in persistent, saturating decreases in crowding, while MG132 increased crowding over short timescales (Fig. S6). To quantify the effects of these drugs on crowding, we calculated the time-averaged change in crowding over time for each trajectory (Fig. 5C), noting large decreases for ActD and cycloheximide of approximately ∼2*k_B_T* and ∼1*k_B_T*. Surprisingly, however, our sequencing data show that knockdown of transcription-associated genes can significantly increase cell surface crowding. We speculated that this might be a fitness effect, and so we calculated the CDF for R-protein knockdowns (specifically cytosolic RPL/RPS genes) compared to core essential genes^44^ (with ribosomal genes removed), as well as the rest of the Jurkat genome (Fig. 5D), and found a statistically significant shift in the ribosomal protein group of approximately Δ*ρ* = −0.55 (adjusted *p* = 0.02), suggesting that this was a mechanistically relevant effect rather than a fitness effect.

### Cell surface RNA is a significant contributor to surface crowding

We speculated that the differing effect between translational and transcriptional inhibition was due to the presence of cell surface RNAs. RNAs—particularly noncoding RNAs, including ribosomal RNAs (rRNAs), have recently been observed on the surface of the cell in several systems^45,46,47,48^. Following previous studies^47^, we treated cells with RNase A without permeabilization for 15 minutes and found that it decreased crowding with a similar magnitude to dilute trypsinization, which we have previously shown lowers crowding by digesting proteins on the cell surface^17^. However, it has also been observed that csRNAs are generally difficult to stain without first clearing the cell surface, which may be because bulky proteins sterically block access to the short RNAs^48^. Based on this insight, we first treated cells with trypsin before subsequently applying an RNase A treatment. With this combination, we found that crowding decreased by approximately 1.3*k_B_T*, significantly greater than nontreated control and consistent with the magnitude of the ActD crowding change (Fig. 5E). Most strikingly, we found that this effect was larger than the sum of trypsin alone and RNase A alone, and larger than reversing the order of trypsin and RNase A treatments.

Next, we investigated whether cell surface crowding by RNA-protein complexes was conserved in other cell types. We treated several cell lines–Ramos cells, derived from B lymphocytes, and HL60s, K562s, and THP-1s, which are all myeloid-derived, with RNase, trypsin, or trypsin followed by RNase. We estimated the surface energy change by subtracting the nontreated from the RNase-only treated energy and comparing this to the energetic difference between trypsin-only and trypsin followed by RNase (Fig. 5F). We observed that all cell lines were below the line of slope 1, indicating that the energetic change due to RNase was greater for cells pre-treated with trypsin, and that cell surface RNA and proteins synergistically contribute to cell surface crowding. However, the difference was larger for cell lines that had a larger baseline response to RNase. Taken together, these data suggest that while proteins may play a role in protecting csRNAs, the presence of csRNA itself represents a large and significant steric barrier.

Finally, we sought to test whether removing csRNA from primary T cells would impact their surface crowding and ability to respond to TCR triggering. We performed surface stimulation assays on primary murine thymocytes (Fig. 6A). First, to confirm that our trypsin and RNase surface treatments recapitulated the changes we observed in our cultured cell lines, we measured crowding in thymocytes after treatment with trypsin followed by RNase A as previously described. Consistent with our data in other cell types, we found that RNase after trypsinization resulted in a substantially and statistically significant decrease in crowding (an approximated 0.4 *k_B_T*) compared to trypsinization alone or treatment with the sialidase neuraminidase (Fig. 6B).

**Figure 6:**
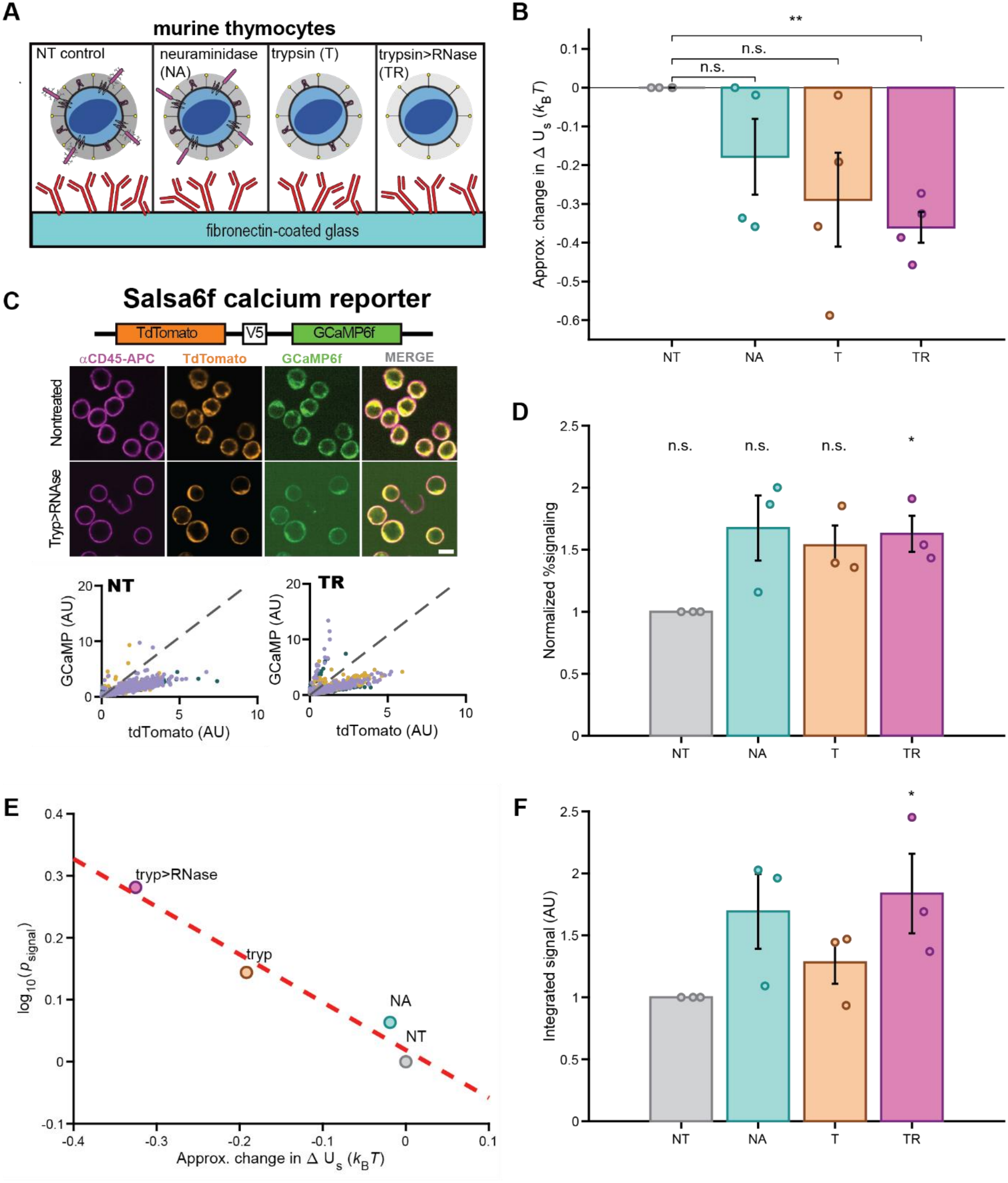
Lower crowding is associated with higher calcium signaling sensitivity. **A**, For surface stimulation experiments, murine thymocytes were plated on anti-CD3 coated glass dishes and imaged after 20-40 minutes of incubation. **B,** Crowding was estimated in wild type thymocytes and following extraction and treatment with neuraminidase, trypsin, or trypsin followed by RNase; bars reflect average over *N*=4 biologically independent replicates, and error bars reflect SEM. Statistical significance was assessed by paired two-sided *t* test followed by Bonferroni correction for multiple hypothesis testing, with *p=*0.248 (ns), 0.145 (ns), and 0.004 (**\*\***) for each condition respectively. **C,** Calcium signaling was read out using a murine Salsa6f ratiometric fluorescence reporter. Thymocytes from Salsa6f transgenic mice were labeled with CD45 and imaged following 20-40 minutes of surface stimulation with anti-CD3 antibody. Bottom panels: For each surface perturbation, ratiometric fluorescence was calculated over cells (*N*=3 biologically independent replicates, *n*=3000-4000 cells per replicate per condition) and normalized per replicate (corresponding to orange, blue, and yellow points). Threshold was calculated based by taking two mean absolute deviations from the mean ratio in the nontreated control condition (purple line). **D,** Percentage of cells above the signaling threshold was normalized to the nontreated condition and averaged over *N*=3 biologically independent replicates; *p=*0.166 (ns) for neuraminidase, *p=*0.079 (ns) for trypsin, and *p*=0.047 (*) for trypsin followed by RNase treatment by one-sided paired *t* test followed by Bonferroni correction for multiple hypothesis testing. Error bars reflect standard error of the mean. **E,** For an example replicate, the approximated change in crowding energy was compared to signaling probability over each of the four perturbations, which together produced a linear trend with slope = −0.8 ± 0.1 (*p=*0.02 by F test against constant model). **F,** Integrated signal intensity, calculated as the average fluorescent ratio weighted by the percentage of cells signaling was greater in the trypsin+RNase condition The signal increased after neuraminidase treatment and decreased for trypsin treatment, but saw a statistically significant (*p*=0.04 (*) by paired one-sided Student’s *t* test) increase in signal after treatment with trypsin followed by RNase.

Next, we performed the same surface treatment in thymocytes expressing a Salsa6f calcium signaling reporter^49^, which allows for the quantification of calcium flux into the cell based on ratiometric fluorescence of GCaMP6f, which rapidly fluoresces upon calcium influx, and constitutively fluorescent tdTomato, which reflects the total amount of construct expression (Fig. 6C). We plated the treated thymocytes on glass coated with an anti-CD3 antibody and fibronectin and quantified the ratiometric fluorescence for each cell (Fig. 6D). After classifying the cells as signaling or not (Fig. S7), we found that the fraction of cells signaling in response to CD3 engagement was significantly increased for treatment with trypsin followed by RNase, but not the other two conditions, and there was a strong within-replicate correlation between crowding change and signaling frequency, if paired (Fig. 6E). Furthermore, quantifying the integrated signaling response as the product of signaling cells by Salsa fluorescence ratio, we found that this ratio slightly increased due to trypsin or NA treatment alone, but increased most with trypsin followed by RNase treatment (Fig. 6F). These results indicate that removing csRNA from primary T cells reduces their cell surface crowding and can enhance their ability to respond to TCR triggering.

## Discussion

This study demonstrates that cells have multiple routes to maintain and modulate surface accessibility by altering cell surface crowding (Fig. 7). Our screen confirms that knockdown of large, highly glycosylated surface proteins can reduce cell surface crowding. However, our data show that individual knockdowns of surface proteins have modest effects on crowding, while intracellular factors, including actin organization and biosynthetic flux appear to have larger effects on crowding. Increased net protein production likely results in higher cell surface crowding, which may be a secondary consequence of increased gene expression in cancers associated with a denser, immune-avoidant glycocalyx^9,14^. Changes in gene expression can take tens of minutes to hours, but our work shows that cells have faster means to alter surface accessibility.

**Figure 7:**
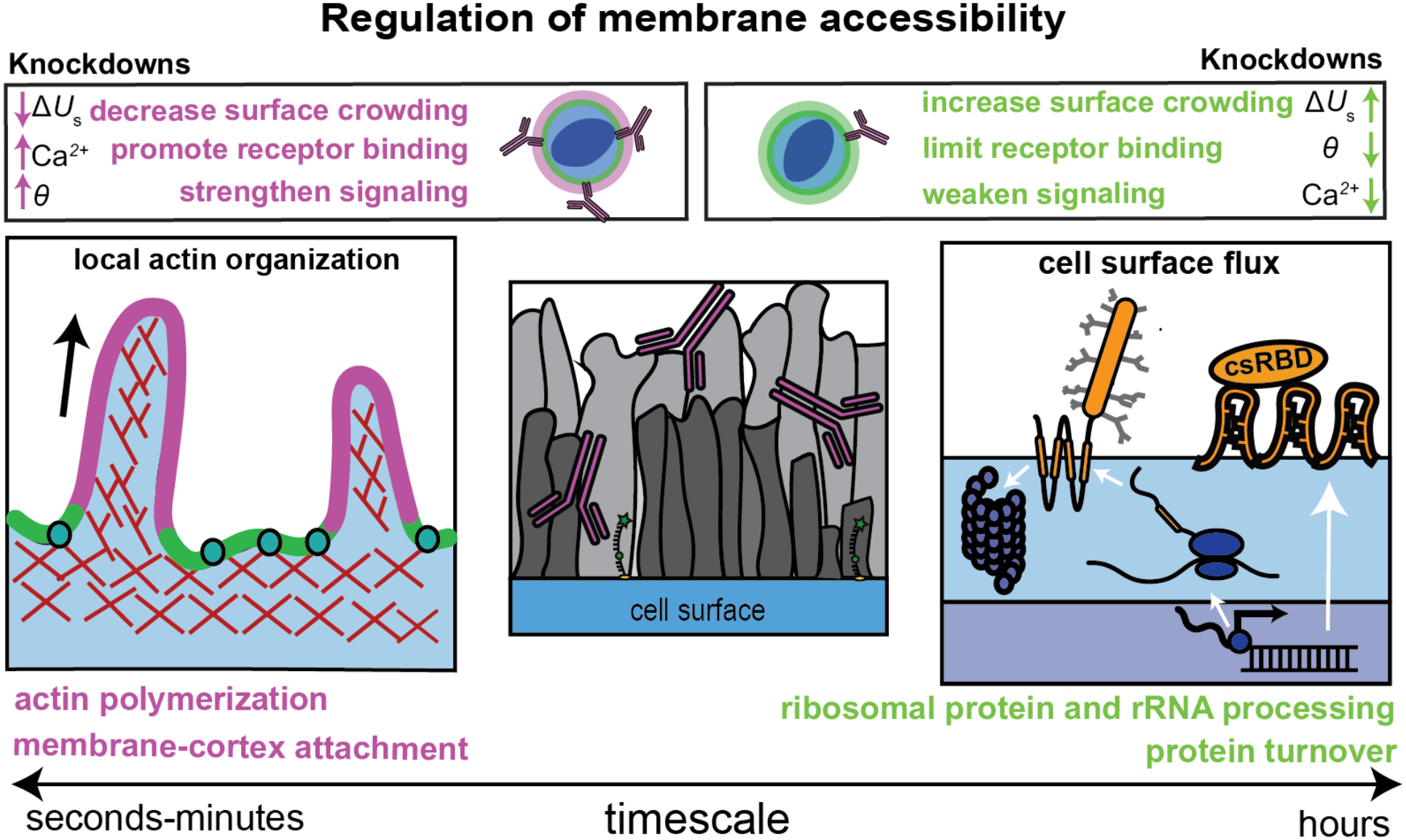
A model for the regulation of cell surface accessibility. We present two key ways in which the cell can regulate its membrane accessibility: 1) Organization and polymerization of the actin cytoskeleton can locally and dynamically regulate crowding by increasing local membrane area, and 2) biosynthetic flux results in the production or degradation of bulky, heavily glycosylated proteins with multiple extracellular domains decrease accessibility. Cell surface RNAs and RBPs play a major role in the second mechanism, resulting in the presentation of protected charge on the cell surface that limits receptor binding.

Cells can rapidly manipulate membrane-cortex attachment and effective membrane area, using local actin polymerization and modified tethering. While it is well known that actin is required for immune synapse formation, mild doses of actin depolymerizer have been found to increase signaling activity in B cells^50^. Our results may explain this counterintuitive result, wherein decreased actin attachment to the membrane increases available membrane area and reduces steric barriers due to crowding, increasing TCR engagement. Similarly, T cells actively search for their targets using actin-rich protrusions or microvilli, which then contact antigen presenting cells^51^ and are thought to aid in overcoming a target cell’s glycocalyx^52^. If the surface crowding on these protrusions is reduced as the cell membrane is extended, as supported by our single-cell imaging data, binding proteins such as the T-cell receptor that localize to the microvillar membrane may become locally more favorable. We speculate that the cell may use this mechanism to explore its environment.

These dynamic changes to the organization of the membrane may not be limited to rearranging tethered proteins. While it is unsurprising that gene expression plays a role in maintaining surface crowding, we find that transcription plays a quantitatively greater role than translation, which is puzzling. We hypothesize that our results reflect a new role for csRNAs in cell surface crowding. The full effect of csRNA was only apparent after pre-treating the cells with trypsin, suggesting that csRNAs are sterically protected by large proteins on the surface^47,48^. Interestingly, our screen showed that knockdown of *RPL23* and *RPS13*, two genes coding for ribosomal proteins, substantially increases crowding, contrary to our results suggesting that disrupting gene expression should generally decrease crowding. We speculate that disrupted ribosome synthesis may result in the export of ribosomal RNAs, potentially as a stress response^53^, which are believed to represent a significant portion of csRNAs^47^. The increased csRNAs would increase surface crowding and decrease accessibility, consistent with our data.

However, the mechanism by which relatively small RNAs might confer such a strong steric barrier to the surface is unclear. Charge could be one mechanism, but it has also been shown that csRNAs associate into nanoscale clusters by providing multivalent crosslinking to cell surface RNA-binding proteins (csRBPs)^48^. These RNA-dependent clusters^54^ may present a mesoscopic barrier to membrane accessibility; however, their structure may prevent easy accessibility to RNase, further underscoring the necessity of pre-treatment with trypsin in our experiments to access and remove the csRNAs. Combined with the large crowding changes due to csRNA digestion and transcriptional inhibition, our results are consistent with the hypothesis that csRNAs present a major steric barrier to membrane accessibility, potentially via multivalent csRNA-csRBP clustering. We show that the presence of csRNA can have functional consequences at cell-cell interfaces. Upon removal of this csRNA barrier, primary thymocytes showed an increased amplitude of calcium signaling. These findings suggest that accelerated or disrupted rRNA production, which is strongly associated with both cancer and autoimmune disease, may further crowd the cell surface, lower surface accessibility, and promote immune evasion.

While our findings establish a role for cell surface RNA as a steric barrier with consequences for signaling in murine T cells, they do so with limited context and specificity. Our primary means of manipulating cell surface RNA was treatment with RNase A, which is highly nonspecific to the type of RNA degraded. Similarly, the RNAs removed were made more accessible by trypsinization, which limits our ability to determine which protein components shield them. Our sequencing results indicate that perturbing ribosomal assembly increases crowding, but it is unclear which RNA species mediate the crowding that we observe and remove through enzymatic treatment. Similarly, our observation that surface proteins shield csRNAs is consistent in direction but varies in magnitude across cancer cell lines we tested. We hypothesize that this may be related to hyperactive ribosome production in cancer, but we have not yet tested whether ribosomal knockdowns would be a dominant perturbation to crowding in each of these lines.

Our CROWD-seq measurements on Jurkat cells have successfully identified genes that impact cell surface crowding, even though over 99% of knockdowns change the energy barrier to membrane binding of an antibody-sized molecule by less than 0.4*k_B_T*. These effects are consistent with our observations that trypsinizing cells only results in about a 0.5*k_B_T* decrease in crowding^17^, suggesting that larger changes in crowding are controlled by pathway-level regulation rather than through individual genes. Future work will interrogate the pathways identified in Jurkat cells in other cell types and lines, particularly those with high expression of tall glycoproteins like mucins, to determine whether the modest role for specific surface glycoproteins is specific to lymphocytes.

In this work, we presented findings from a genome-wide CRISPRi knockdown screen designed to identify both intracellular and surface protein-coding genes that influence cell surface crowding. Our development of CROWD-seq, a platform that can quantify energetic barriers to cell surface binding in units of energy (*k_B_T*) at genome scale, may provide candidate targets and design principles for engineering cell surfaces for therapeutic and regenerative medicine applications.

## Acknowledgements

We thank Sofi Quinodoz and Jacob Steenwyk for advice on genomics and bioinformatic analysis. We also thank Kira Buttrey, Caitlin Cornell, Elizabeth May, Sungmin Son, and the rest of the Fletcher Lab for useful discussion. We acknowledge funding from an Innovation Award from the Laboratory for Genomics Research. D.A.F. is a Chan Zuckerberg Investigator. D.S.W.L. is supported by a Burroughs Wellcome Fund Career Award at the Scientific Interface. E.A.R. and E.J.Y.K. acknowledge support from NIH NIAID R01 AI064227, and D.A.F. and D.S.W.L. acknowledge support from NIH NIGMS R01 GM134137.

We thank Mary West and Pingping He of the QB3 Cell and Tissue Analysis Facility and High-Throughput Screening Facility for flow cytometry and plasmid library preparation assistance; Dr. Kartoosh Heydari, Melanie Delacroix, and Anita Wong Lin of the UC Berkeley Cancer Research Lab Flow Cytometry Core Facility for assistance with cell sorting; and Norma Neff and Amanda Seng of the CZI Biohub Genomics Core Facility for Illumina sequencing assistance.

## Author Contributions

D.S.W.L. and D.A.F. designed the study. D.S.W.L. and D.A.F. wrote the manuscript with the input of all authors. D.S.W.L. performed cell culture, microscopy, flow cytometry, and sequencing experiments and data analysis. E.J.Y.K. performed murine and flow cytometry experiments and data analysis. D.A.F. and E.A.R. supervised the research.

## Data and Code Availability

Data and code associated with this manuscript are available on Zenodo at http://doi.org/10.5281/zenodo.24671357. Any further information can be requested from the corresponding author.

## AI Usage Disclosure

Claude Opus 4.8, 5.0, and 5.5 and Google Gemini Flash were used to assist in developing code for visualizing and analyzing data, and they were used for proofreading but not generating text. The authors attest that all illustrations are original to them and created without the use of AI.

## Methods

### Cell culture and maintenance

All cell lines were acquired from the Barker Hall Cell Culture Facility at UC Berkeley, including the dCas9-KRAB-BFP Jurkat line, which was a kind gift from the Jacob Corn lab. The M2 cell line was a kind gift from the Guillaume Charras lab. Lenti-X 293T and M2 cells were cultured in DMEM media supplemented with GlutaMax (Thermo Fisher Scientific 10566016), 10% FBS, and 1% pen-strep. Jurkat, THP-1, Ramos, and HL-60 cells were cultured in RPMI (Corning 10-040-CV) with 10% FBS and 1% pen-strep (Thermo Fisher Scientific 15140122). K562 cells were cultured in RPMI with 10% FBS, 1% pen-strep, and 1% sodium pyruvate (Thermo Fisher Scientific 11360070). Cells were split every two days at 1:5 and kept in an incubator at 37°C and 5% CO_2_.

### Lentiviral preparation and cell line generation

Lentivirus was produced by transfecting HEK293T cells with the plasmid of interest, pCMV-dR8.91, and pMD2.G (1.5 µg, 1.33 µg, and 0.167 µg per 35 mm well) using Mirus TransIT-293 Transfection Reagent per manufacturer’s protocol. After 60-72 hours, supernatant containing viral particles was harvested and filtered with a 0.45 μm syringe filter (Corning). Supernatant was immediately used for transduction or aliquoted and stored at −80°C. Cells were spinfected at a final concentration of 2-2.5 million per mL virus-containing media in 6 well plates with 8 µg/mL polybrene (Sigma-Aldrich) for 2 hr at 33C. Transduction efficiency was assessed two days later by flow cytometry and cells were selected by treatment with 0.75 µg/mL puromycin for two days or until the percentage of transduced cells was 95% or greater.

For the CRISPRi pooled screen, lentivirus was grown in a 15 cm plate of HEKs, using 8 µg of CRISPRiv2 plasmid library^26^ (a kind gift from the Jonathan Weissman lab which was amplified by Mary West and Pingping He of the QB3 Cell and Tissue Analysis Facility). This yielded 30 mL lentivirus, which was used to spinfect approximately 100M Jurkat cells at a rate of about 30%, which were thereafter grown in T175 flasks.

### Mouse handling and husbandry

Mice were bred and maintained under pathogen-free conditions in accordance with guidelines approved by the Institutional Animal Care and Use Committees at the University of California, Berkeley. Salsa6f (Stock No. 031968) and CD4Cre (Stock No. 017336) mice were purchased from the Jackson Laboratory and crossed together for conditional expression in thymocytes.

### Murine thymocyte collection

For collection of B6 and Salsa6f thymocytes, thymic lobes were dissected from euthanized mice and mechanically dissociated in glass dounce homogenizers. Cells were strained through 70 μm nylon mesh filters to remove tissue clumps. Following centrifugation, red blood cells were removed with ACK (Ammonium-Chloride-Potassium) lysing buffer, and thymocytes were washed once before resuspension in complete RPMI (cRPMI) (10% FBS, 8mM HEPES, 1 mM sodium pyruvate, 55 μM β-mercaptoethanol, nonessential amino acids, L-glutamine, penicillin-streptomycin) for subsequent use.

### Flow cytometry based crowding sensor measurements

Crowding sensor measurements were performed as previously described using an Attune CytPix flow cytometry (Thermo Fisher Scientific)^16,17^. The crowding sensor oligo, 5′-FITC-TTTTTT-biotin-TTT-cholesterol-3′, was ordered from IDT and resuspended at 100 μM. For microscopy experiments, the FITC modification was replaced by a Cy3. Cells were pelleted and resuspended in PBS. They were then chilled on ice for 15 minutes and incubated with oligo at a concentration of 50nM. Cells were then washed three times by centrifugation and resuspension and incubated with the desired concentration of Alexa Fluor 647-conjugated anti-biotin antibody BK-1/39 (Santa Cruz Biotechnology, sc-53179) at a cell density of ∼20000 per 200 μL. For microscopy experiments using the Cy3 sensor, a Alexa Fluor 488-conjugated version of the same biotin antibody was used. Cells were then assayed in a 96-well format using the autosampler of an Attune CytPix Flow Cytometer with the BRV6Y configuration and the factory default filters. Data were analyzed using a custom script in MATLAB. The occupancy ratio θ was calculated by taking the ratio of 647 fluorescence (RL1-H) to 488 fluorescence (BL1-H). The occupancy ratio was then fit to a Langmuir isotherm to calculate the *K*_d_, which was normalized to the previously-published SLB-bead condition^17^.

Gating methods for each experiment are included in *Supplementary Information*.

### CRISPR screening

#### Sample preparation

For each screen replicate, approximately 100 million cells (∼1000X library size) were harvested and incubated at a density of 2 million/mL on ice in PBS for 20 minutes. Then, they were incubated with the oligo sensor at a final concentration of 50 nM for a further 20 minutes on ice, washed twice in PBS, and then incubated with 0.5 µg/mL biotin antibody. After 40 minutes, paraformaldehyde containing the same concentration of antibody was added to a final concentration of 4%. Finally, cells were washed with PBS and resuspended at a concentration of about 5-10 million/mL for sorting.

#### Cell sorting

Cell sorting was performed using a BD Aria Fusion at the Flow Cytometry Core Facility at the Cancer Research Laboratory at UC Berkeley. For each replicate, cells were analyzed by gating for BFP positive cells; then, the top and bottom 25% of cells were sorted based upon the ratio of the APC (i.e., far red) to FITC (i.e., 488) channel at a flow rate of 5.

#### Library preparation

After sorting, genomic DNA was extracted using a gDNA FFPE purification kit (Zymo Research). First, cells were digested with Proteinase K overnight at 55C and then incubated at 94°C for 20 minutes. RNAse was added for 5 minutes at 20°C and samples were then processed following kit instructions.

Library amplification by polymerase chain reaction following Weissman lab protocol (https://weissman.wi.mit.edu/crispr/) was performed using the Phusion High-Fidelity Polymerase (NEB) PCR kit. Briefly, one PCR reaction was performed per 500 ng of gDNA per sample using the following indexing primers (Integrated DNA Technologies):

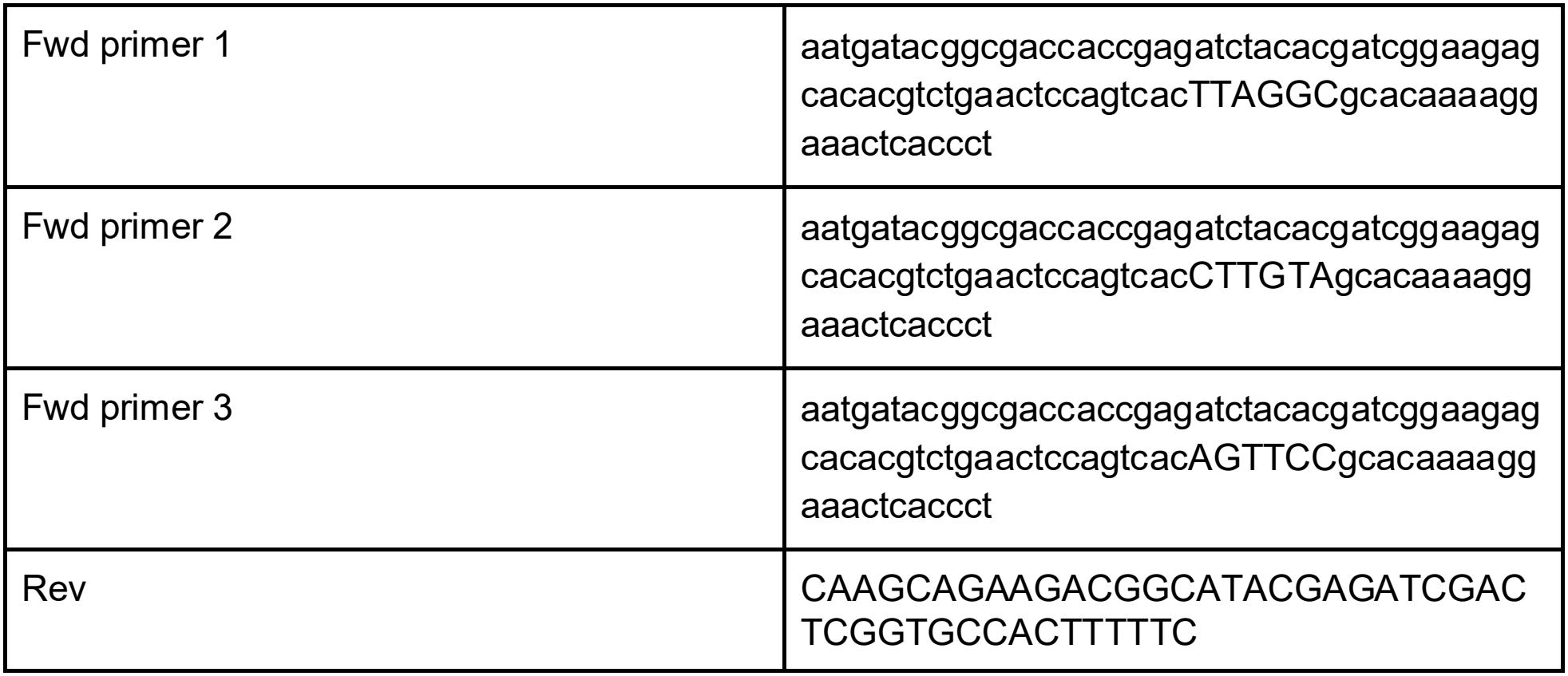

The following PCR settings were used:

- 98°C, 30s
- 23 cycles

98°C, 30s
56°C, 15s
72°C, 15s
72°C, 10min
- 7°C hold.

PCR cleanup was then performed by double SPRI bead purification at 0.65x and then 1X following published protocols. Quality control was performed at the QB3 Genomics core facility using an Agilent 2100 Bioanalyzer.

#### Illumina sequencing

NGS was performed by the Genomics Platform at the Chan Zuckerberg Biohub San Francisco. Libraries were pooled for multiplexing and run on a NextSeq 2000 P3 with 1.1 billion clusters with sequencing primers GTGTGTTTTGAGACTATAAGTATCCCTTGGAGAACCACCTTGTTG and TGATAACGGACTAGCCTTATTTAAACTTGCTATGCTGTTTCCAGCTTA.

### Single knockdown generation

For cloning single knockdowns, a small amount of library plasmid was first restriction digested with BstXI and BlpI (NEB), followed by gel purification. The relevant sgRNA primers, detailed in Table S2 (Integrated DNA Technologies), were annealed at room temperature in an annealing buffer containing 20 mM potassium acetate, 6 mM HEPES, and 0.4 mM magnesium acetate at a pH of 7.4. The annealed primers and digested backbone were then ligated with T4 ligase (NEB). Ligation products were then transformed into XL-1 blue E. coli (QB3 Macro Lab, UC Berkeley) and plated on LB plates with carbenicillin resistance. Colonies were picked, grown in an overnight liquid culture with antibiotic selection, miniprepped (Qiagen) and verified by Sanger sequencing (Barker Hall Sequencing Facility, UC Berkeley) and alignment to the original CRISPRiv2 backbone.

### Pharmacological and enzymatic surface treatments

Cells were incubated at 37°C and 5% CO_2_ in their typical growth media supplemented a final concentration of: 1 µM actinomycin D (Sigma-Aldrich, A9415, 5mM stock), 100 µM cycloheximide (Sigma-Aldrich 01810, 1M stock), 10 µM MG132 (Cayman Chemical Item No. 10012628, stock 10 mM). Each drug was dissolved in cell culture-grade DMSO (Sigma-Aldrich D8418) at 1000-10,000X working concentration so that final concentrations of DMSO in the culture medium were 0.01-0.1%. Following incubation for appropriate duration (0-24 hours, depending on the experiment), cells were centrifuged at 500x*g* and resuspended in PBS. They were then chilled and used for crowding sensor experiments as described elsewhere.

For actin-related drug experiments, cells were incubated in growth media supplemented with 10 µM NSC668394 (EMD Millipore Corp, 341216, 10 mM stock) or 2 µM cytochalasin D (Invitrogen, PHZ1063, 2 mM stock) again diluted in DMSO at least 1000X working concentration. Following a 30-minute incubation, cells were similarly centrifuged at 500x*g*. However, for these experiments, because actin depolymerization and ezrin inhibition are both rapidly reversible, resuspension and all subsequent crowding sensor experiment incubations and washes were performed in PBS containing the same concentration of ezrin inhibitor or cytoD as reported above.

For surface treatment experiments, including those on the murine thymocytes, approximately 1-2 million cells were first pelleted by centrifugation for 1 minute at 500x*g* and resuspended in PBS to remove growth media; trypsin in EDTA (Corning 25-053-CI) was added to a final concentration of 0.05%. Following 10 minutes of incubation at room temperature, the trypsin was quenched with 1mL of growth media. Cells were then pelleted again and resuspended in 100 µg/mL Monarch RNAse A (New England Biolabs T3018L, stock concentration 20 mg/mL diluted in PBS). Cells were then incubated at 37°C and 5% CO_2_ for 15 minutes. Finally, RNase was washed out by diluting, resuspending, and washing the cells in PBS before proceeding with downstream experiments.

For neuraminidase treatments, 1 million thymocytes were treated with neuraminidase from C. perfringens at 125 mU/ml (stock 125 U/mL in PBS) for 1 hour at 37°C and 5% CO_2_.

### Genomic analysis

Library alignment and read counts were calculated in Jupyter notebook using publicly available code associated with the original CRISPRiv2 library used^26^, calculating effect size based upon the ratio of guide abundance in the two sorted populations and taking the top 3 of 5 largest effect sizes per gene to estimate the per-gene log2FC. Follow-up sequencing analyses, figure outputs, and image analysis were performed using custom code in MATLAB and R, which are available on Zenodo at http://doi.org/10.5281/zenodo.24671357.

Preranked GSEA analysis^33,34^ was performed in R^55^ using RStudio (2026.05.0+218, Posit). First, all gene knockdowns were filtered for Jurkat expression level greater than 3 transcripts per million based on published RNAseq data^28^ and ranked based on their effect size *ρ*; this list was used as the GSEA background. Then, using clusterProfiler^35^ with *fgsea* algorithm^56^, the effect size-ranked list was used to test against gene sets from Gene Ontology (BP/CC/MF terms), KEGG, and Reactome^57^. For each term, *p* value was calculated using fgseaMultilevel using clusterProfiler’s default settings of nPermSimple=1000 permutations and eps=1e-10. Gene sets of size 100-2000 were tested and adjusted using the Benjamini-Hochberg procedure within each gene collection, keeping terms with FDR<0.1. To define “themes”^58^ and collapse term redundancy, enriched terms were pooled across the three gene list sources and split by normalized enrichment score sign (NES; negative indicates knockdown increases crowding). We hierarchically clustered terms by average linking leading edge genes, using EnrichmentMap’s gene-overlap similarity metric^36^ (overlap coefficient|*A* ∩ *B*| / *min*(|*A*|, |*B*|)) and a cutoff of 0.5^33^.

### Microscopy

Microscopy samples using the crowding sensor were prepared similarly to flow. Eight-well imaging dishes were first coated with 20 µg/mL fibronectin (Corning 356008). For M2 cells, cells were then plated and grown overnight; for Jurkat cells, they were plated at the time of imaging and allowed to sediment. Cells were first incubated for 15 minutes in PBS on ice and then for 20 minutes in 50 nM oligo sensor (labeled with Cy3, Integrated DNA Technologies), washed three times in chilled PBS, and finally incubated for 40 minutes in 0.05 µg/mL anti-biotin antibody (Alexa Fluor 488, BK-1/39, Santa Cruz Biotechnology). Cells were imaged immediately thereafter at room temperature to prevent warming and endocytosis of the probe. All images were taken using a Nikon W1 Sora spinning disk unit and a Plan Apo 60X objective (NA=1.4) and an Orca Fusion BT CMOS camera (Hamamatsu), with a 568 laser to image Cy3 and a 488 laser to image FITC.

For Salsa thymocyte imaging, 96 well glass bottom plates (Greiner 655892) were incubated with 50 µL of PBS containing 20 µg/mL fibronectin and 1 µg/mL anti-CD3 for at least 1 hour at 37°C. Surface treated thymocytes were stained with anti-CD45 antibody at a concentration of 1 µg/mL for 20 minutes on ice. Then, the 96 well plate was aspirated, approximately 10^5^ cells were plated into each well, and the plate was centrifuged at 300x*g* for 2 minutes before incubating for 20 minutes on ice and subsequently imaging them for Salsa activation.

### Image analysis

#### Jurkat and M2 cell surface crowding

Image analysis was performed using custom code developed in MATLAB. For M2 cell analysis, approximately circular cells were individually manually cropped from microscopy images and segmented using an intensity threshold in the oligo channel. The cell mask was then fit to a circle, and the fluorescence ratio was calculated for each pixel following background subtraction; the crowding level was then binned by each pixel’s radial displacement from the center of the cell normalized by the average radius of the cell surface mask, and the fluorescent ratio of antibody to oligo was averaged for each bin and over each cell, using thresholds for radial displacement defining the cell surface and either blebs or protrusions which were set manually. The fluorescent ratio was used to output compound crowding images.

For Jurkat cells, cells were imaged for 25 frames at 5 frames a second and time averaged following a photobleaching correction based upon total frame intensity. Cells were roughly segmented for each imaged field and exported as individual crops. For each single cell crop, images were registered to correct for translation between the oligo and antibody channels and then segmented based upon the oligo (Cy3) channel. The cell surface was defined as the shell within 1 micron of the outer bound of the intensity-based mask. To identify protrusions, the resulting mask was filled, opened with a radius of 0.45 times the cell radius, and the cell surface mask was subtracted. Cells containing protrusions of at least 200 pixels were selected and used for subsequent analysis following manual inspection of segmentation masks. Ratiometric crowding images were constructed by taking the pixelwise fluorescence ratio following time averaging and then background subtraction. Protrusions were segmented and masks were output and identified by manual inspection (Fig. S4).

#### Salsa6f imaging to quantify calcium signaling activity

For each surface treatment condition and replicate, at least 3 3×3 fields of cells were imaged and segmented using the 560 channel (tdTomato) using the cytoplasmic model from CellPose^59^. For each channel, mean fluorescence intensity (MFI) was calculated for each cell and normalized by dividing by the average MFI for each well. To calculate the calcium signaling output, the fluorescence ratio was taken over each cell following background subtraction, which was calibrated using local pixels far from any cells for each image. The signaling threshold was set to 2 mean absolute deviations from the average fluorescence ratio in the untreated condition (see Fig. S7E for details). The percentage of signaling cells was calculated as the fraction of cells greater than this threshold for each condition and replicate. The fraction of cells signaling was then normalized to the nontreated control for each replicate, averaged, and plotted.

