## Supplementary Information and Figures for "Genome-scale cell surface crowding measurements identify regulators of plasma membrane accessibility"

### *Comparison of sequencing to flow cytometry data*

By both measuring the crowding distribution for a population of cells by flow cytometry and sequencing that same pool of cells, we obtain a distribution of cells, $f(x_i, \theta)$ where $x_i$ is a discrete variable indicating the gene (the guide RNA sequence) and $\theta$ is the crowding sensor binding ratio. Each gene $x_i$ has a particular sensor binding ratio $\theta_i$, and we assume that there is an underlying transformation, $\xi(x_i) = \theta_i$ (i.e., that each barcode can take some crowding level).

By measuring the crowding readout by flow cytometry, we obtain the distribution of $\theta$ for a particular population, which can be expressed at the marginal distribution of $f(x_i, \theta)$ in $\theta$, i.e., $F_\Theta(\theta) = \sum_i^N f(x_i, \theta)$. Similarly, sequencing gives an estimate of the frequency for each knockdown in the population, $\rho(x_i) = \int f(x_i, \theta) d\theta$. By definition, these marginal distributions can be related to one other by conditional probability: $F_{gene}(x_i) = \int f_{X|\Theta}(x_i|\theta) F_\theta(\theta) d\theta$, which can be rewritten using the transformation between $x_i$ and $\theta$: $F_{gene}(x_i) = \int \delta\left(\theta - \xi(x_i)\right) F_\theta(\theta) d\theta = {\Sigma_i}^K F_\theta\left(\xi(x_i)\right)$ where $K$ is the number of roots of $\theta - \xi(x_i)$. However, since $\xi(x_i)$ is itself unknown, a direct mapping between the $\theta$ and $x_i$ cannot be drawn with a single distribution.

However, because we use sorting to bias our distributions, we can define two distributions, $f^{sparse}(x, \theta)$ and $f^{crowd}(x, \theta)$. We can define the relative probability of finding a particular gene or sensor ratio as a ratio of these two distributions $\frac{f^{sparse}(x,\theta)}{f^{crowd}(x,\theta)}$. Therefore, $\frac{{F_{gene}}^{sparse}(x_i)}{{F_{gene}}^{crowd}(x_i)} = \frac{\int {f^{sparse}}_{X|\Theta}(x_i|\theta) F_\theta(\theta) d\theta}{\int {f^{crowd}}_{X|\Theta}(x_i|\theta) F_\theta(\theta) d\theta} = \frac{\int \delta(\theta - \xi(x_i)) {F^{sparse}}_\theta(\theta) d\theta}{\int \delta(\theta - \xi(x_i)) {F^{crowd}}_\theta(\theta) d\theta} = \frac{{\Sigma_i}^K F_\theta^{sparse}(\xi(x_i))}{{\Sigma_i}^K F_\theta^{crowd}(\xi(x_i))}$. However, the function $\xi(x_i)$ is identical regardless of distribution. If we also assume that $\xi(x_i)$ is one-to-one, i.e., that each knockdown has a particular crowding level, we can simplify the above equation to $\frac{{F_{gene}}^{sparse}(x_i)}{{F_{gene}}^{crowd}(x_i)} = \frac{F_\theta^{sparse}(\theta_i)}{{{F_\theta}^{crowd}}_\theta(\theta_i)}$. Realizing that we defined the log2 fold change as $\rho(x_i) = log_2 \left(\frac{{F_{gene}}^{sparse}(x_i)}{{F_{gene}}^{crowd}(x_i)}\right)$ and the relative likelihood $\lambda(\theta_i) = log_2 \left(\frac{F_\theta^{sparse}(\theta_i)}{F_\theta^{crowd}(\theta_i)}\right)$, $\lambda(\theta_i) = \rho(x_i)$ and we can estimate the binding ratio for any particular gene knockdown based upon the frequency of its occurrence in the two populations for binding ratios present in both distributions.

Finally, if we then assume that the average cell in the original population (including nontarget controls) has an occupancy $< \theta >$ and is equally likely to be found in either sorted population, $\lambda(< \theta >) = 0$, and we can calculate the surface crowding energy relative to the average sensor occupancy, i.e., $\exp(\Delta U_s) = K_d / {K_d}^{avg} = < \theta > / \theta$ in the limit of $c \ll K_d$, allowing us to estimate $\Delta U_s$.

#### *Model Implementation*

In the implementation of our model, we first define a function $p_{sort}$ to describe “noisy” sorting; for a cell with particular value $\theta$ (setting $\theta_{mean}$=1), the chance that it is sorted into the “sparse” bin is $p_{sort}(\theta)$, while the chance of being sorted into the “crowded” bin is $1 - p_{sort}(\theta)$. We can then consider the case where $p_{sort}(\theta) = \frac{\theta^K}{1+\theta^K}$, where a lower $K$ corresponds to “noisier” or less accurate sorting. Then, following sorting, for an underlying crowding ratio distribution $F(\theta)$, $F_{sparse}(\theta) \propto F(\theta)p_{sort}(\theta)$, while $F_{crowd}(\theta) \propto F(\theta)(1 - p_{sort}(\theta))$. Then, $F_{sparse}(\theta)/F_{crowd}(\theta) \propto \theta^K$. Notably, as $K -> \infty$, since $0 < \theta < 1$, $F_{sparse}(\theta)/F_{crowd}(\theta) = 0$, while $K -> 0$, $F_{sparse}(\theta)/F_{crowd}(\theta)$ is a constant, demonstrating that neither “perfect” sorting nor “random” sorting are informative. However, for intermediate $K$, $\rho \propto -K \log(\theta) \propto -K\Delta U_s$ (where $\theta$ is in units of $\theta_{mean}$, as shown in Fig. 1).

Empirically, we found that the relative probability function is well-fit by a hyperbolic tangent function, i.e., $\rho = L \tanh(K\Delta U_s/kT) + b$, where the parameter $K$ describes the slope and how “sharp” the sorting is ($K \approx 5$ in our data); over the regime where $\Delta U_s << 1/K$, $\rho \propto K\Delta U_s$ as our simple estimation predicts. If there is a constant ‘mis-sorting’ rate at large values of $\Delta U_s$, then $\rho$ will saturate, giving the function a sigmoidal appearance as seen in the data in Fig. 2. Lastly, asymmetry in the distributions owing to the sorting being ratiometric over two separate channels will result in an offset and thus the $b$ term.

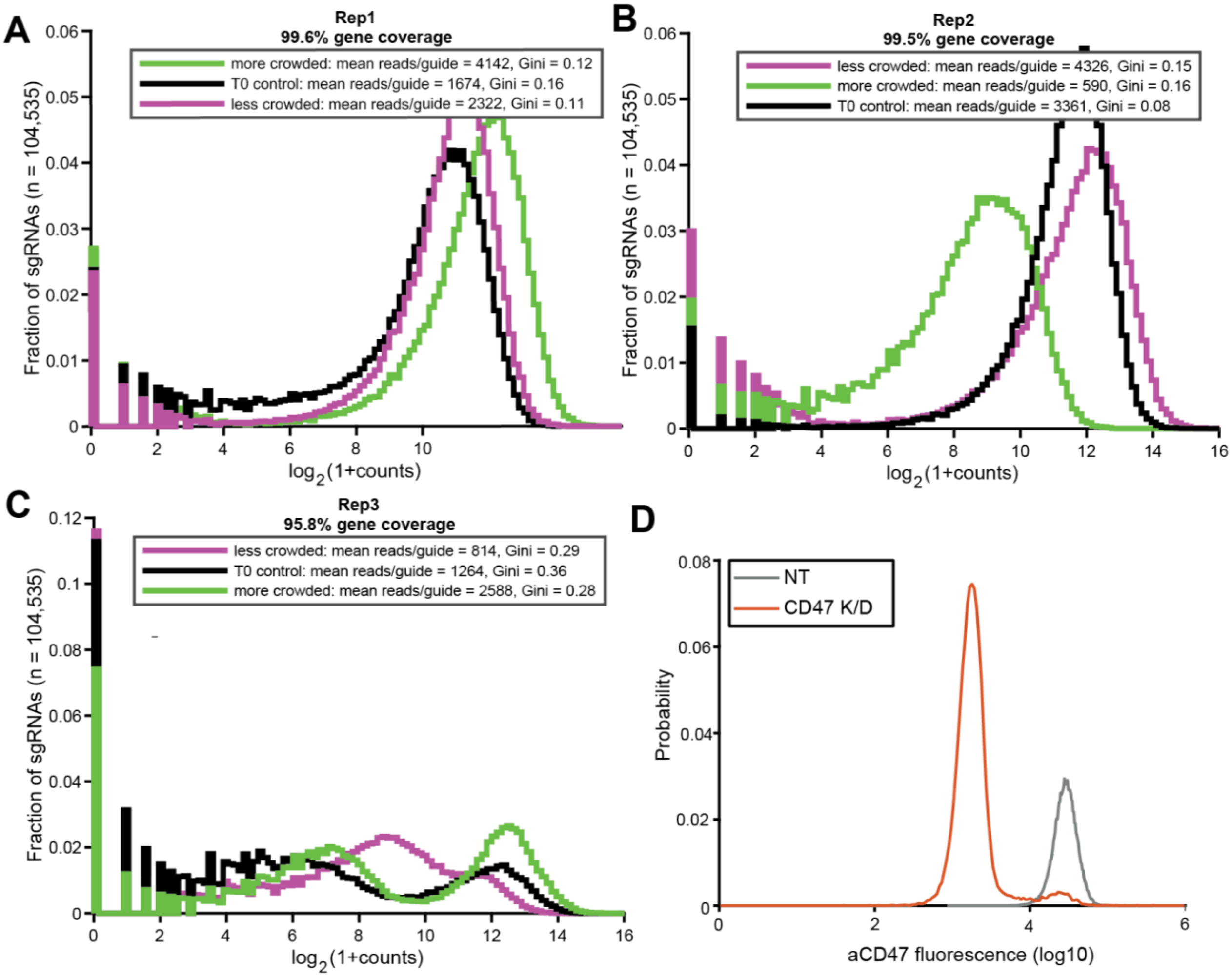


**Fig. S1**: **Validation of sgRNA coverage and knockdown**. **A-C**, For the sparse, crowded, and pre-sorted populations of each of the three biological replicates, the number of counts was calculated for each sgRNA in the library (104,350 total sequences) following sequence alignment. Over 95% of guides were covered in each of the three replicates, with over 99% in two of them. 428 guides of the 104350 were missing from all three replicates. **D**, Knockdown efficiency was validated by performing flow cytometry on a single CD47 knockdown following lentiviral transduction and puromycin selection, demonstrating complete knockdown in the population.

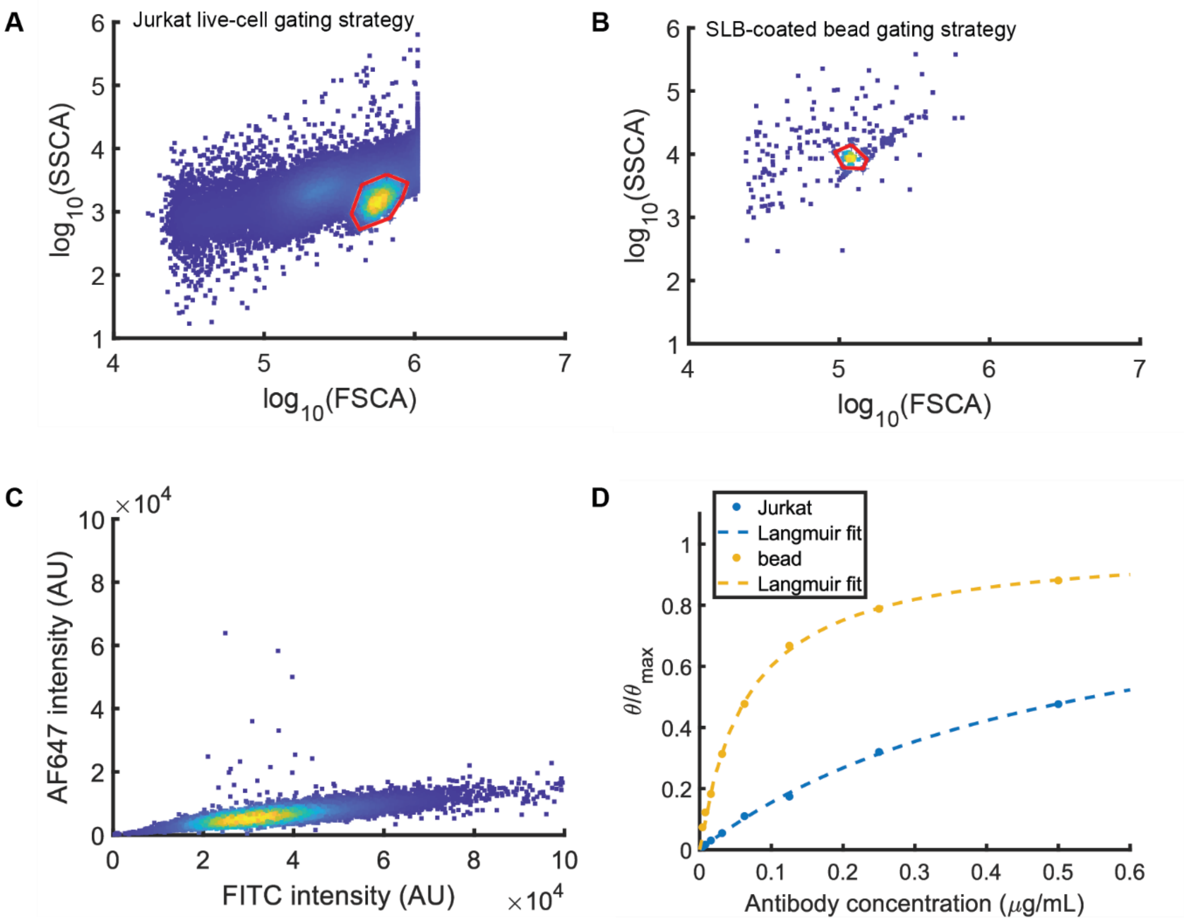



**Fig. S2: Gating and Langmuir isotherm fitting in flow cytometry readouts.** **A,** Live cell gate for Jurkat cells identified by forward and side scatter. **B,** SLB-coated beads were also identified by SSCA/FSCA gates. **C**, The occupancy ratio was calculated by taking the average ratio of antibody binding (AF647) fluorescence to oligo fluorescence (FITC). **D,** For all conditions, a Langmuir isotherm was fit over a range of antibody concentrations to calculate the effective dissociation constant and then $\Delta U_s$.

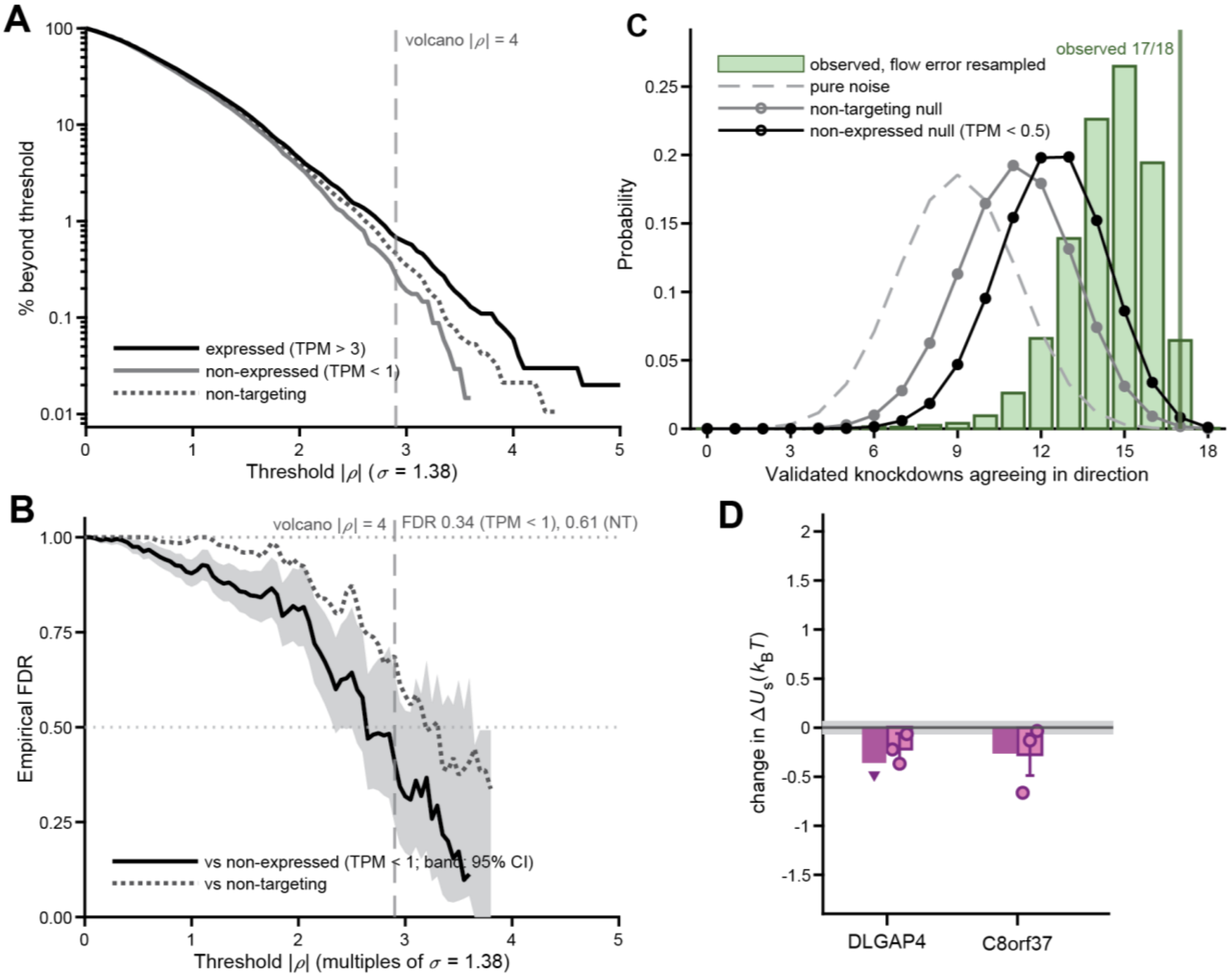



**Fig. S3:** Threshold determination and FDR analysis for validation and screening experiments. **A**, Based on the $\rho = 4$ threshold, the percentage of genes beyond the threshold for expressed (TPM>3), nonexpressed (TPM<1), and non-target controls. **B**, The ratio of expressed genes to pseudogenes determined the false discovery rate (FDR) at each candidate threshold; FDR failed to drop past about 40-50% even for extreme effect sizes, indicating either a noisy screening result or a tightly distributed effect size distribution. **C,** Using the single-guide knockdown line validation measurements, we calculated the chance that that our results could have been achieved based on pure noise (dashed line indicating binomial distribution with 18 trials and a 50% chance of obtaining the correct direction, $p = 7.2 \times 10^{-5}$), the nontarget null distribution (solid grey line, $p = 0.0018$), or non-expressed genes (black line, $p = 0.0074$). **D**, Individual comparison of screen readout versus individual knockdown crowding measurement for genes without known functions in Jurkat cells, though both are known to be expressed in lymphoid cells. The DLGAP4 protein is associated with a membrane associated guanylate kinase primarily associated with cytoskeletal scaffolding in neural synapses[1], while *C8orf37* is associated with cilia in photoreceptor cells, but may be associated with actin protrusions in immune cells[2].

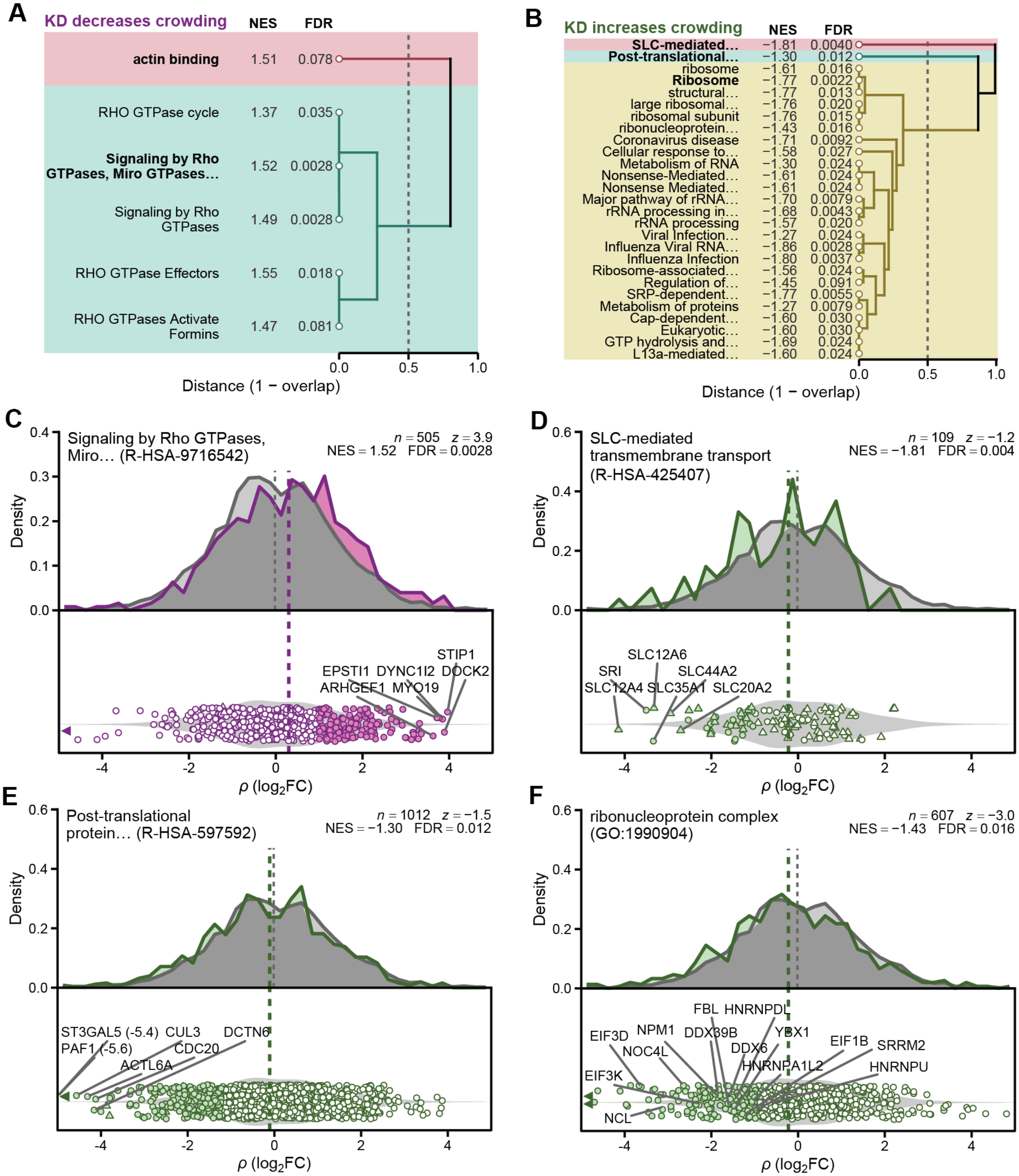


**Fig. S4**: Preranked GSEA analysis. **A,** GO terms identified with positive normalized enrichment score corresponded to knockdown decreasing crowding; GO terms identified to be enriched with

FDR less than 0.1 were clustered by average linking leading edge genes using a gene-similarity distance metric and a distance cutoff of 0.5 per theme, thus identifying “actin binding” and “Signaling by Rho GTPases…” as the two themes whose knockdown decreases crowding. **B**, The same analysis as in **A** was performed but for negative NES values to determine which themes corresponded to knockdowns increasing crowding. Ribosomal protein-related terms generally clustered into large theme, and two other terms, “post-translational protein modifications” and “SLC-mediated transmembrane transport” made up the other two themes. **C,** Rho GTPase related signaling were identified as a major theme for knockdowns that decreased crowding by preranked GSEA. Top: effect size distribution for Rho GTPase related genes (R-HSA-9716542) and total expressed gene background (gray). Bottom: Individual gene effect sizes overlaid on a violin plot reflecting overall expressed-gene effect size distribution. Top 6 leading edge genes were highlighted. **D,** Driver genes and effect size distributions for SLC-mediated transporter term, whose knockdown increases crowding, plotted as in **C**. **E,** Driver genes and effect size distributions for post-translational protein modification term, whose knockdown increases crowding, plotted as in **C** and **D**. **F,** Driver genes and effect size distributions for ribonuclear protein complexes identified several RNP-associated proteins which are thought to also localize to the surface; selected member genes were labeled.

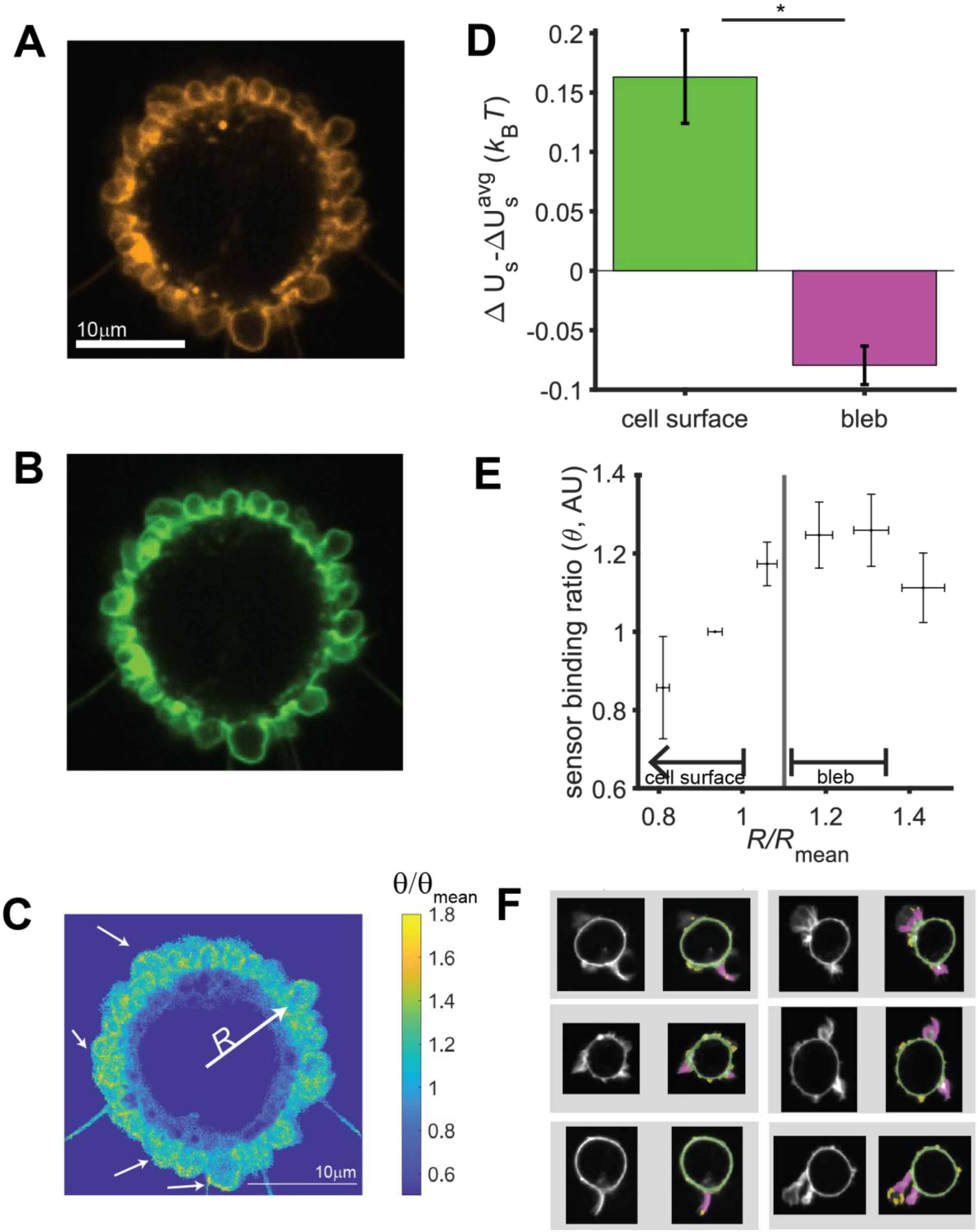



**Fig. S5**: **Subcellular analysis of crowding.** **A,** Filamin-deficient constitutively blebbing M2 melanoma cells were stained with a crowding sensor labeled with Cy3. **B,** FITC conjugated anti-biotin antibody bound to the crowding sensor on the M2 cell surface. **C,** Pixel-wise sensor occupancy was estimated by taking the ratio of antibody to oligo fluorescence. **D,** Cells were segmented based upon oligo fluorescence; pixels were binned by radial distance from the center.

The cell surface and bleb surface were determined visually to be separated at about $1 - 1.1R_{mean}$; the cell surface binding ratio was calculated for pixels with $0.5 < R/R_{mean} < 1$, and the blebs were described as being $1.1 < R/R_{mean} < 1.3$. **E,** Sensor occupancy was calculated as a function of radial distance from the cell center, binned, and averaged over N=7 cells gathered over 3 biologically independent replicates. The fluorescence ratio was calculated for the cell surface and for blebs over all cells and normalized to the mean cell surface fluorescence of each cell, revealing that blebs had significantly higher occupancy ($p=0.02$ by two tailed t test) and thus lower crowding. **F**, Example segmentation and pixel classification for protrusions on Jurkat cells. For these images, green masking indicates cell body, magenta masking indicates protrusion thicker than 1 μm and larger than 200 pixels in area (included in analysis), and yellow indicates thin protrusions (not included in analysis).

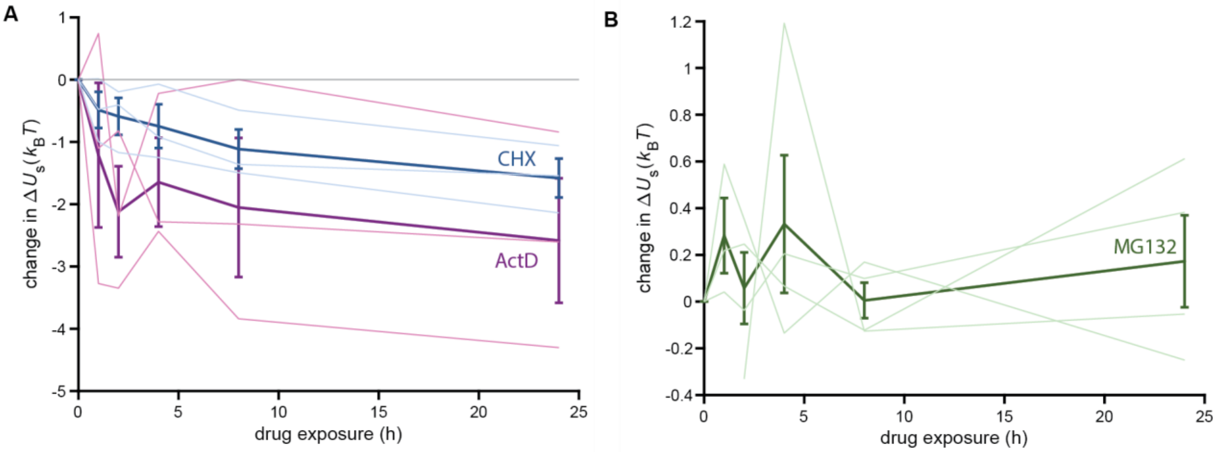



**Fig. S6,** Drug treatment crowding trajectories. **A**, Cells were cultured and treated with cycloheximide (100 µM, magenta trajectories) or actinomycin D (navy trajectories, 1 µM) at staggered intervals from 0-24 hours; cells were then harvested and crowding was measured. Surface crowding was measured and normalized to the 0 hr (untreated) control. Error bars reflect SEM over 3 biologically and technically independent replicates, which are individually plotted in lighter color. **B**, Cells were cultured and treated with proteasomal inhibitor MG132 (10 µM) for 0-24 hours. Surface crowding was measured and normalized to the 0 hr (untreated) control. Error bars reflect SEM over 3 biologically and technically independent replicates, which are individually plotted in lighter color.

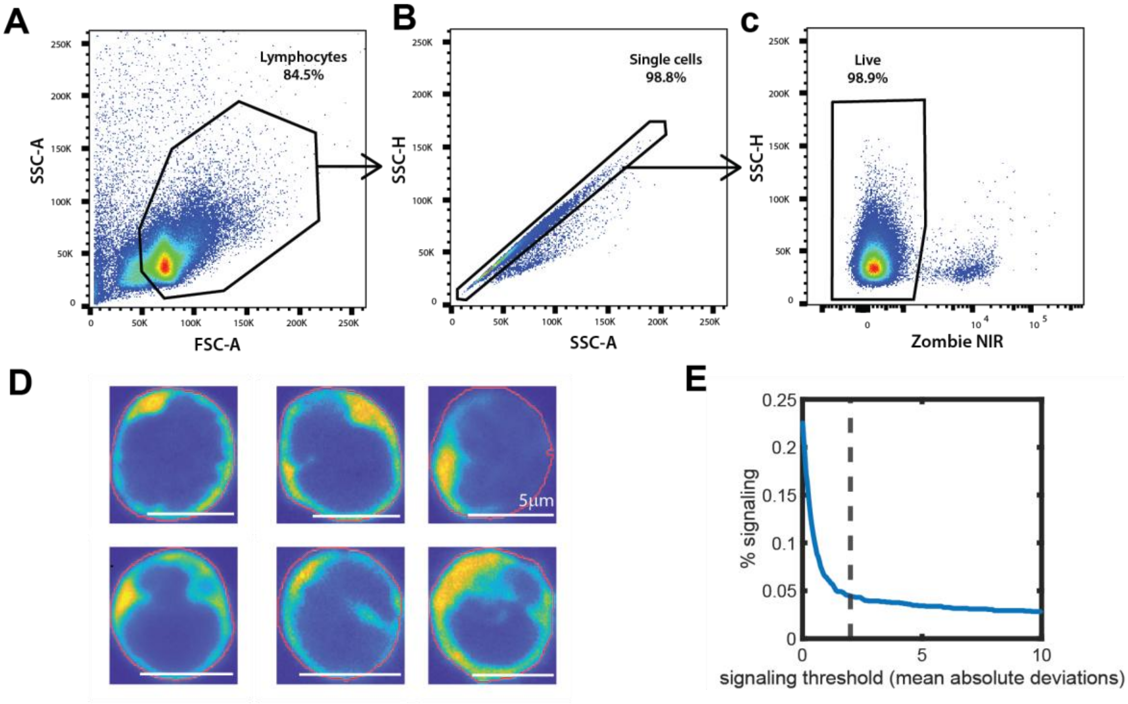


**Fig. S7: Analysis for thymocyte surface perturbation and signaling.** **A,** Gating strategies for flow cytometry performed on thymocyte samples to measure bulk crowding, gating for lymphocytes first using forward vs side scatter area. **B,** Singlets were gated based on side scatter area vs height. **C,** Live cells were gated based on being negative for the live-dead stain Zombie near-infrared (NIR). **D,** Example CellPose segmentation results for Salsa6f based upon tdTomato fluorescence. **E,** Threshold determination for ratiometric signaling readout. Threshold was determined based upon the point at which the percentage of signaling cells saturates, parametrized as 2 mean absolute deviations above the population mean.

**Table S1: effect size for individual knockdowns, compared to sequencing readout**

| Gene | Single KD $\Delta U_s$ $(k_{\mathrm{B}}T)$ | SEM $\Delta U_s$ $(k_{\mathrm{B}}T)$ | $\rho$ (log2FC) | SEM $\rho$ | Inferred $\Delta U_s$ $(k_{\mathrm{B}}T)$ | Selection rationale |
| --- | --- | --- | --- | --- | --- | --- |
| ADAT3 | 2.76 | 0.19 | 4.36 | 1.26 | 2.52## | Hit |
| ARPC3 | 2 | 0.434 | 2.07 | 1.65 | 2.78 | Actin-related |
| AVIL | 2.08 | 0.484 | 2.85 | 2.25 | 2.72 | Actin-related |
| C8orf37 | 2.61 | 0.211 | 3.78 | 1.34 | 2.62 | Hit |
| CD47 | 3.23 | 0.168 | -4.71 | 2.02 | 3.25# | Hit |
| CORO1A | 2.12 | 0.406 | 3.02 | 0.92 | 2.71 | Actin-related |
| DLGAP4 | 2.66 | 0.158 | 4.83 | 1.45 | 2.52## | Hit |
| EIF5 | 3.83 | 0.207 | -3.02 | 0.99 | 3.25# | Hit |
| ESAM | 2.68 | 0.224 | 4.61 | 0.77 | 2.52## | Hit & actin (low expression) |
| GSN | 2.02 | 0.442 | 2.37 | 0.47 | 2.76 | Actin |
| KCNG3 | 3.45 | 0.172 | -4.2 | 0.9 | 3.25# | Hit |
| MEGF9 | 2.48 | 0.302 | 4.36 | 2.07 | 2.52## | Actin-related |
| SEMA4C | 3.64 | 0.065 | 0.39 | 0.6 | 2.86 | Near-neutral control |
| ST3GAL5 | 3.26 | 0.857 | -5.42 | 0.03 | 3.25# | Hit |
| TRIOBP | 2.14 | 0.337 | 3.71 | 1.03 | 2.63 | Actin |
| TTC17 | 2.33 | 0.355 | 3.84 | 0.59 | 2.61 | Actin |
| UBL5 | 3.17 | 0.167 | -5.55 | 2.6 | 3.25# | Hit |
| ZBTB8OS | 3.39 | 0.28 | -4.98 | 0.82 | 3.25# | Hit |

#indicates rho value is at or below minimum saturating value, so inferred Us is a lower bound.

##indicates rho value is at or above maximum saturating value, so inferred Us is an upper bound.

**Table S2: guide primer sequences for single KDs**

| Gene Name | FWD (5’ to 3’) | REV (5’ to 3’) |
| --- | --- | --- |
| ADAT3 | TTG GTG GAG AAC CCG AGA CCT CGG TTT AAG AGC | TTA GCT CTT AAA CCG AGG TCT CGG GTT CTC CAC CAA CAA G |
| ARPC3 | TTG GGA GCA GGA TCC AGG TAC AGG TTT AAG AGC | TTA GCT CTT AAA CCT GTA CCT GGA TCC TGC TCC CAA CAA G |
| AVIL | TTG GTG CGG CCA TTA CTA AGC TAG TTT AAG AGC | TTA GCT CTT AAA CTA GCT TAG TAA TGG CCG CAC CAA CAA G |
| C8orf37 | TTG GGC CAG GCG ATT CAA GAT GGG TTT AAG AGC | TTA GCT CTT AAA CCC ATC TTG AAT CGC CTG GCC CAA CAA G |
| CD47 | TTA GCT CTT AAA CTT ACA GGC AGG ACC GAC CGC CAA CAA G | TTG GCG GTC GGT CCT GCC TGT AAG TTT AAG AGC |
| CORO1A | TTG GGC GCG GCC ACC CCG GAG GCG TTT AAG AGC | TTA GCT CTT AAA CGC CTC CGG GGT GGC CGC GCC CAA CAA G |
| DLGAP4 | TTG GCT CGG GCC GGG CTG CGT GAG TTT AAG AGC | TTA GCT CTT AAA CTC ACG CAG CCC GGC CCG AGC CAA CAA G |
| EIF5 | TTG GCA GAG CGA GAA CAT TCC AGG TTT AAG AGC | TTA GCT CTT AAA CCT GGA ATG TTC TCG CTC TGC CAA CAA G |
| ESAM | TTA GCT CTT AAA CTG GGT GTC AGC GGC TCG GCC CAA CAA G | TTG GGC CGA GCC GCT GAC ACC CAG TTT AAG AGC |
| GSN | TTG GAG TGC CGC AGC AGC AGG TAG TTT AAG AGC | TTA GCT CTT AAA CTA CCT GCT GCT GCG GCA CTC CAA CAA G |
| KCNG3 | TTG GCC TGC GGC CGC GAA TCC GGG TTT AAG AGC | TTA GCT CTT AAA CCC GGA TTC GCG GCC GCA GGC CAA CAA G |
| MEGF9 | TTG GGC GGC GGC GCA GCA CAA CAG TTT AAG | TTA GCT CTT AAA CTG TTG TGC TGC GCC GCC |

| | | |
| --- | --- | --- |
| | AGC | GCC CAA CAA G |
| SEMA4C | TTG GGC CGC GCT GGA GAA AGA GCG TTT AAG AGC | TTA GCT CTT AAA CGC TCT TTC TCC AGC GCG GCC CAA CAA G |
| ST3GAL5 | TTG GCT CTC GCG CCC ATT CAG CTG TTT AAG AGC | TTA GCT CTT AAA CAG CTG AAT GGG CGC GAG AGC CAA CAA G |
| TRIOBP | TTG GGG AGA AGG GCG ACG ACC CGG TTT AAG AGC | TTA GCT CTT AAA CCG GGT CGT CGC CCT TCT CCC CAA CAA G |
| TTC17 | TTG GAG CCT GGG CCG GAG CAA GGG TTT AAG AGC | TTA GCT CTT AAA CCC TTG CTC CGG CCC AGG CTC CAA CAA G |
| UBL5 | TTG GTG GAG CTA CAC AAA GCG GGG TTT AAG AGC | TTA GCT CTT AAA CCC CGC TTT GTG TAG CTC CAC CAA CAA G |
| ZBTB8OS | TTG GGC ACA CTC CCG CGG CAA GAG TTT AAG AGC | TTA GCT CTT AAA CTC TTG CCG CGG GAG TGT GCC CAA CAA G |

**Table S3:** Energetically and statistically significant hits, with manual functional annotation

| Name | rho | rho SEM | p(Mann-Whitney) | TPM | surf | GO category/function (manually annotated from[2,3]) |
| --- | --- | --- | --- | --- | --- | --- |
| ADAT3 | 4.36 | 1.26 | 0.00210 | 7.49 | 0 | translation / tRNA modification |
| ANKRD50 | 4.78 | 1.9 | 0.00637 | 8.05 | 0 | endosomal trafficking (retromer) |
| APBB1 | 3.25 | 2.42 | 0.00163 | 4.89 | 0 | transcription / nuclear signaling |
| ASNA1 | -3.93 | 1.53 | 0.00208 | 137.45 | 0 | membrane protein biogenesis (ER tail-anchor insertion) |
| C10orf88 | 3.72 | 2.07 | 0.00552 | 15.42 | 0 | mitochondrial / ABC-transporter regulation |
| C8orf37 | 3.78 | 1.34 | 0.00117 | 3.09 | 0 | ciliary protein |
| CD47 | -4.71 | 2.02 | 0.00327 | 134.68 | 1 | membrane protein / immune signaling |
| CDC20 | -4.12 | 0.302 | 0.00352 | 220.8 | 0 | cell cycle |
| COL6A1 | 3.33 | 1.02 | 0.00357 | 6 | 0 | ECM / collagen |
| CUEDC2 | 4.04 | 0.21 | 0.00953 | 117.77 | 0 | ubiquitin pathway / signaling |

| | | | | | | |
|---|---|---|---|---|---|---|
| DCAKD | -3.51 | 1.12 | 0.00475 | 56.44 | 0 | CoA biosynthesis (metabolism) |
| DLGAP4 | 4.83 | 1.45 | 0.00244 | 22.87 | 0 | synaptic scaffold (neuronal) |
| EIF3I | 4.81 | 0.888 | 0.0195 | 291.4 | 0 | translation |
| EIF5 | -3.02 | 0.985 | 0.000801 | 330.99 | 0 | translation |
| EPSTI1 | 3.72 | 2.19 | 0.00451 | 3.54 | 0 | interferon-stimulated / immune |
| FGF11 | 4.73 | 0.866 | 0.00401 | 9.3 | 0 | ion channel regulation (intracellular FGF) |
| GFER | -4.13 | 1.84 | 0.00719 | 52.65 | 0 | mitochondrial import / redox |
| GLB1L | -3.58 | 2.23 | 0.00237 | 4.01 | 0 | glycosidase (lysosomal-like) |
| GPN3 | -5.49 | 1.44 | 0.00142 | 46.8 | 0 | RNA Pol II biogenesis / nuclear transport |
| HMGN1 | -3.54 | 1.73 | 0.00109 | 583.54 | 0 | chromatin / transcription |
| LAGE3 | 4.4 | 0.582 | 0.00386 | 98.33 | 0 | translation / tRNA modification (KEOPS complex) |
| LDLR | 4.25 | 1.78 | 0.00309 | 44.79 | 1 | membrane protein / lipid uptake (endocytosis) |

| | | | | | | |
| --- | --- | --- | --- | --- | --- | --- |
| MAVS | -3.76 | 0.939 | 0.00475 | 24.83 | 0 | innate immune signaling (mitochondrial membrane) |
| MSANTD3 | 4.25 | 0.247 | 0.0121 | 35.22 | 0 | poorly characterized (predicted DNA-binding domain) |
| MVB12B | 4.18 | 3.63 | 0.00666 | 20.92 | 0 | endosomal sorting (ESCRT) |
| PRIM2 | -5.57 | 0.879 | 0.00382 | 32.86 | 0 | DNA replication |
| PSIP1 | 3.34 | 1.81 | 0.00104 | 143.17 | 0 | transcription / chromatin |
| RPL23 | -7.98 | 2.53 | 0.0836 | 2255.22 | 0 | translation / ribosome |
| RPN1 | -3.8 | 0.997 | 0.00409 | 166.15 | 1 | N-linked glycosylation (ER membrane, OST complex) |
| RPS13 | -4.7 | 0.255 | 0.00338 | 1491.18 | 0 | translation / ribosome |
| RPTOR | -3.71 | 0.92 | 0.00646 | 33.85 | 0 | mTORC1 signaling |
| SIKE1 | 4.44 | 1.63 | 0.00375 | 97.8 | 0 | innate immune signaling (negative regulator) |
| SLC12A4 | -4.14 | 1.34 | 0.00346 | 13.59 | 1 | membrane transporter (ion transport) |
| SLC12A6 | -3.32 | 0.4 | 0.00313 | 10.58 | 1 | membrane transporter (ion transport) |
| SPTSSA | -4.92 | 0.903 | 0.00186 | 18.41 | 0 | sphingolipid biosynthesis (ER membrane) |

| | | | | | | |
|---|---|---|---|---|---|---|
| ST3GAL5 | -5.42 | 0.0339 | 0.00221 | 9.92 | 0 | glycosylation (glycosphingolipid biosynthesis) |
| SUPT6H | 3.71 | 1.06 | 0.00597 | 80.73 | 0 | transcription elongation |
| TFR2 | -4.21 | 0.562 | 0.0122 | 16.02 | 0 | membrane protein / iron uptake |
| UBL5 | -5.55 | 2.6 | 0.00219 | 631.17 | 0 | splicing (spliceosome) |
| VPS29 | -4.43 | 1.22 | 0.0153 | 177.37 | 0 | endosomal trafficking (retromer) |
| ZADH2 | -4.42 | 1.73 | 0.0124 | 35.75 | 0 | poorly characterized (putative oxidoreductase) |
| ZBTB8OS | -4.98 | 0.821 | 0.000874 | 65.62 | 0 | poorly characterized (predicted zinc-finger/BTB, transcription-related) |
| ZKSCAN4 | 3.5 | 1.65 | 0.00305 | 8.5 | 0 | transcription factor (KRAB/SCAN zinc finger) |
